# Parasite evolution across the global beekeeping mosaic

**DOI:** 10.64898/2026.12.15.774286

**Authors:** M. A. Techer, T. Endo, M. Allsopp, A. Arab, M. Basualdo, A. Beaurepaire, A. Brockmann, K. Christmon, S. Dadgostar, B. Dahle, A. Das, P. De la Rúa, H. Delatte, S. Devaraju, U. H. Dukku, N. Eliash, O. Esnault, C. Invernizzi, C. Jack, V. Kowallik, B. Locke, Y. Lu, S. J. Martin, M. Mukminov, P. Neumann, G. Noël, D. Panziera, M. A. Pinto, V. Piou, S. Ramsey, J. Rangel, J. M. K. Roberts, N. Shamaev, E. A. Shuralev, J. Stevanovic, D. vanEngelsdorp, H. Zheng, T. V. Tatarinova, A. S. Mikheyev

## Abstract

Biological invasions often begin with founder effects eroding genetic diversity, yet many invaders thrive. How they adapt is rarely followed through time. Nearly 1,900 *Varroa destructor* genomes from 61 countries over three decades show that the mite evolved rapidly after sweeping the world on its novel host, the western honey bee (*Apis mellifera*). Founding maternal lineages diversified, crossed oceans with trade, and met within colonies. They concealed distinct regional nuclear ancestries that shifted within decades. Where divergent lineages met, hybrids spread with migratory beekeeping, carrying acaricide-resistance mutations on introgressed segments. This recasts *V. destructor* as a global metapopulation connected across a beekeeping mosaic that seeks to control it locally. Invaders of traded hosts may owe as much to host movement as to their traits.

## Introduction

Biological invasions have accelerated as global trade and travel move species across barriers that once constrained their spread ^1,2^, causing lasting ecological and economic damage ^3^. Their long-term success poses an evolutionary paradox. Colonization by few founders can drastically reduce genetic variation just as growing populations face novel environments, yet many invaders adapt and persist ^4^. After founding, selection can act on the standing genetic variation and, together with genetic drift, differentiate introduced populations ^5,6^. Meanwhile, secondary introductions can bring variants from previously differentiated populations into new regions ^7^, and admixture can generate new combinations of existing diversity after establishment ^8^.

Whether these processes actually shaped a successful invasion is difficult to reconstruct, because contemporary sampling alone cannot readily distinguish the genetic legacy of founding events from later changes ^9^. Historical specimens provide the missing temporal reference ^10^, as shown by herbarium genomes linking the success of common ragweed in Europe to interspecific hybridization and selection after arrival ^11^. Yet studies combining large-scale geographic sampling with temporal comparisons remain rare ^12^. Far less is known in host-parasite systems, where intrinsic life-history traits and coevolutionary processes set the pace of adaptation.

The honey bee ectoparasitic mite *Varroa destructor* is an extreme case of the genetic paradox of invasion ^4^. Despite repeated bottlenecks and high inbreeding, this mite spread worldwide and persisted for more than 70 years ^13^. It became the main biotic driver of colony losses ^14^, triggering a devastating parasite-virus crisis in the western honey bee, *Apis mellifera* ^15,16^. Its establishment coincided with the disappearance of free-living colonies in Europe ^17^, and managed ones still suffer heavy losses even with regular mite control ^18,19^. On its original host, the eastern honey bee (*Apis cerana*), it does little harm, as coevolved defenses keep infestation levels low ^20^. By switching to the naive western honey bee introduced in Asia in the late nineteenth century ^21^, the mite escaped these growth constraints ^13^. Similarly, international trade in managed *A. mellifera* honey bee colonies lifted the dispersal limits set by host flight, spreading the mite globally alongside free-living swarms (Fig. 1AB). Despite rich diversity across its native range, the global invasion has been dominated by two mitochondrial lineages, named Korean (K1) and Japanese (J1) haplotypes ^22^, whose origins have been clarified by genomics ^23,24^. Remarkably, these expansions succeeded despite a reproductive biology that exposes the parasite to serial founder effects and incestuous mating. A single foundress, even when virgin, can establish a new infestation ^25^, and in low infestation, her offspring then reproduce predominantly through sib-mating ^26^. Moreover, the loss of heterozygosity can be slowed as males are diploid clones of their mother ^27^. Despite this restricted diversity, invasive mite populations continued to adapt ^28^.

**Fig. 1:**
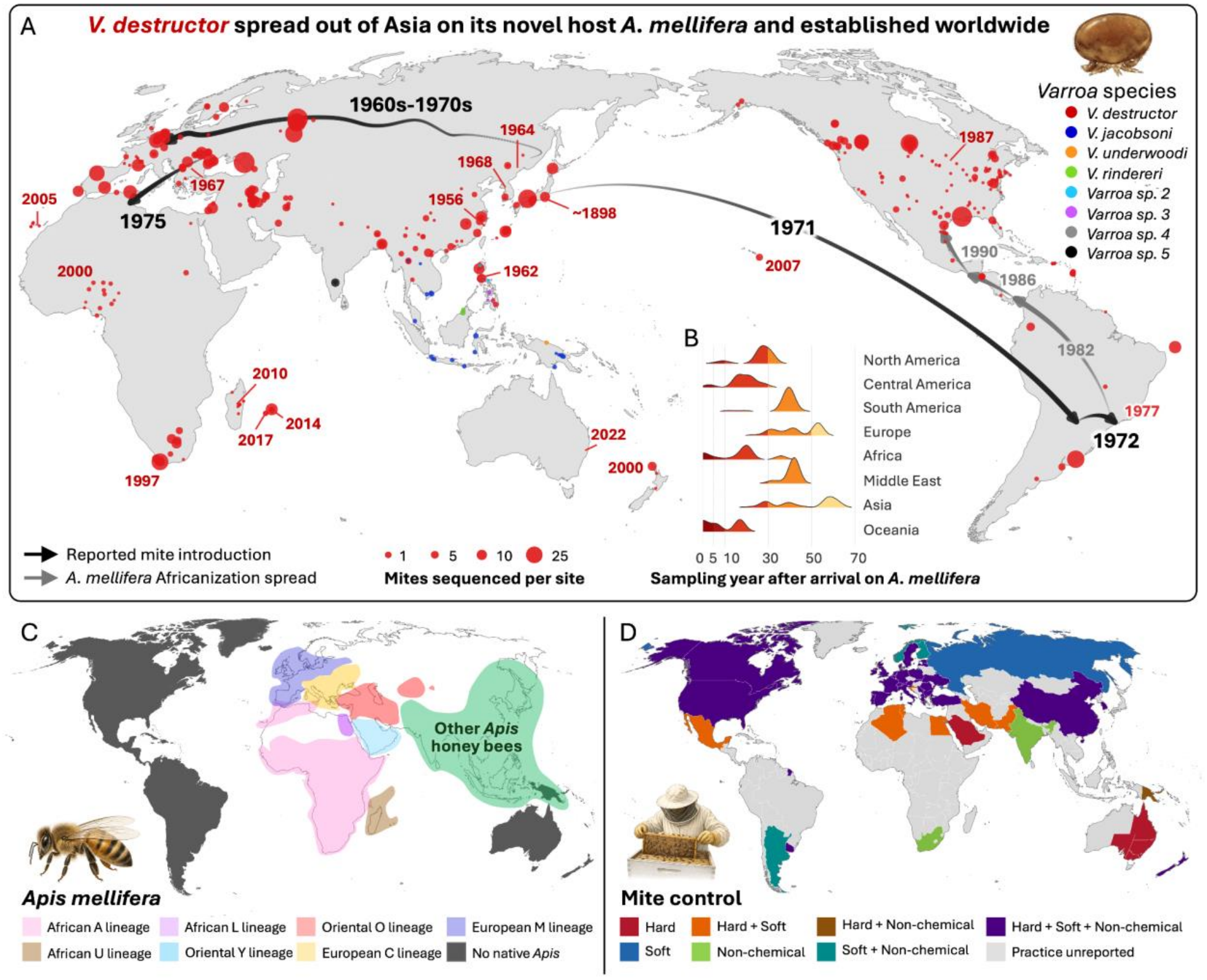
Global temporal sampling captures the host and management mosaic of the *Varroa* mite invasion. The host switch of *V. destructor* from the eastern honey bee *A. cerana* to the western honey bee *A. mellifera* produced a pandemic parasite, but its spread unfolded through a heterogeneous beekeeping landscape. (A) The cosmopolitan presence of *V. destructor* (red) on *A. mellifera* with sampling sites colored by genomic species assignment and scaled by sample number. Asian native-range samples also include other *Varroa* species and divergent lineages. Arrows distinguish reported mite cross-continental movements through *A. mellifera* trade and its Africanization. (B) Regional density plots summarize sampling relative to first reported detection (key dates displayed in red), which may postdate arrival. (C) Native ranges of major *A. mellifera* evolutionary lineages and other *Apis* hosts provide the biogeographic context of host switching and spread across diverse host backgrounds ^55,80^. (D) Literature and field records document the use of synthetic (“hard”) and other (“soft”) acaricides, nonchemical interventions, and combinations ^32,68^. These historical, biotic, and management layers frame *V. destructor* as a successful invader repeatedly exposed to distinct host backgrounds and beekeeper-imposed selective pressures in spite of serial founder effects.

For instance, independent origins of pyrethroid-resistance alleles in European and United States mite populations point to repeated evolutionary responses to chemical control ^29^. These responses unfolded across a global mosaic of honey bee subspecies and control practices (Fig. 1CD), in which host defenses ^30,31^ and beekeeping interventions impose contrasting selection pressures ^32^. In parallel, natural dispersal and human-mediated movements of honey bees create opportunities for genetic exchange among mite populations at a large scale ^33^. European surveys with a few microsatellites have detected shifts in mite genetic structure associated with host resistance and treatment ^34,35^. Yet whether such changes are isolated responses or a general feature of the invasion remains unknown, as population genomic surveys to date offer only a partial and unstandardized perspective ^24,36–38^.

The mite’s well-documented spread makes these questions tractable (Fig. 1AB). Here, we generated whole-genome data from 1,504 single mites and integrated 378 public datasets. The combined dataset spanned 61 countries across six continents, with a temporal sampling encompassing native-host populations and contrasting stages of invasion on *A. mellifera*. Single-mite sequencing allowed us to retrace maternal and nuclear trajectories of post-invasion establishment and even migration using host reads as by-products of the most recent feeding event.

## Results

Our global genomic atlas of 1,882 *Varroa* genomes recovered all four recognized species and candidate new species and lineages across *Apis* hosts. Only *V. destructor* had achieved cosmopolitan expansion on *A. mellifera* (Fig. 1A, Tables S1 and S2), while its sister species *Varroa jacobsoni* remains confined to Oceania on *A. mellifera* ^24,39^. We therefore focused on how genetic variation within invasive *V. destructor* was distributed and changed as it expanded across regions with contrasting invasion histories, honey bee backgrounds, and beekeeping practices (Fig. 1, Fig. S1 and Tables S3-S4).

### Founding maternal lineages in *V. destructor* followed contrasting invasion histories

To assess whether the *V. destructor* global invasion involved more maternal backgrounds than the historically recognized Korean (K1-1) and Japanese (J1-1) founders ^22,40^, we reconstructed complete mitochondrial genomes from native and invaded populations. We identified 75 distinct mitotypes spanning eight maternal lineages ^24,41^ (Fig. S2 and Table S5). This count is conservative, and true diversity is higher in *V. destructor* because more permissive thresholds added rare variants supported by high mitochondrial read depth (Fig. S3 and Table S2). Although *V. destructor* on the original host *A. cerana* showed higher inter-lineage diversity (n = 40, Fig. 2A and Fig. S2), on *A. mellifera* mites carried more intra-lineage diversity, with 39 mitotypes belonging to the Korean K1 and Japanese J1 groups. This result refined, rather than overturned, the classical K1/J1 host-switch model ^22,40,42^ and is consistent with previous demographic estimates of hundreds of haploid founding genomes ^24^.

**Fig. 2:**
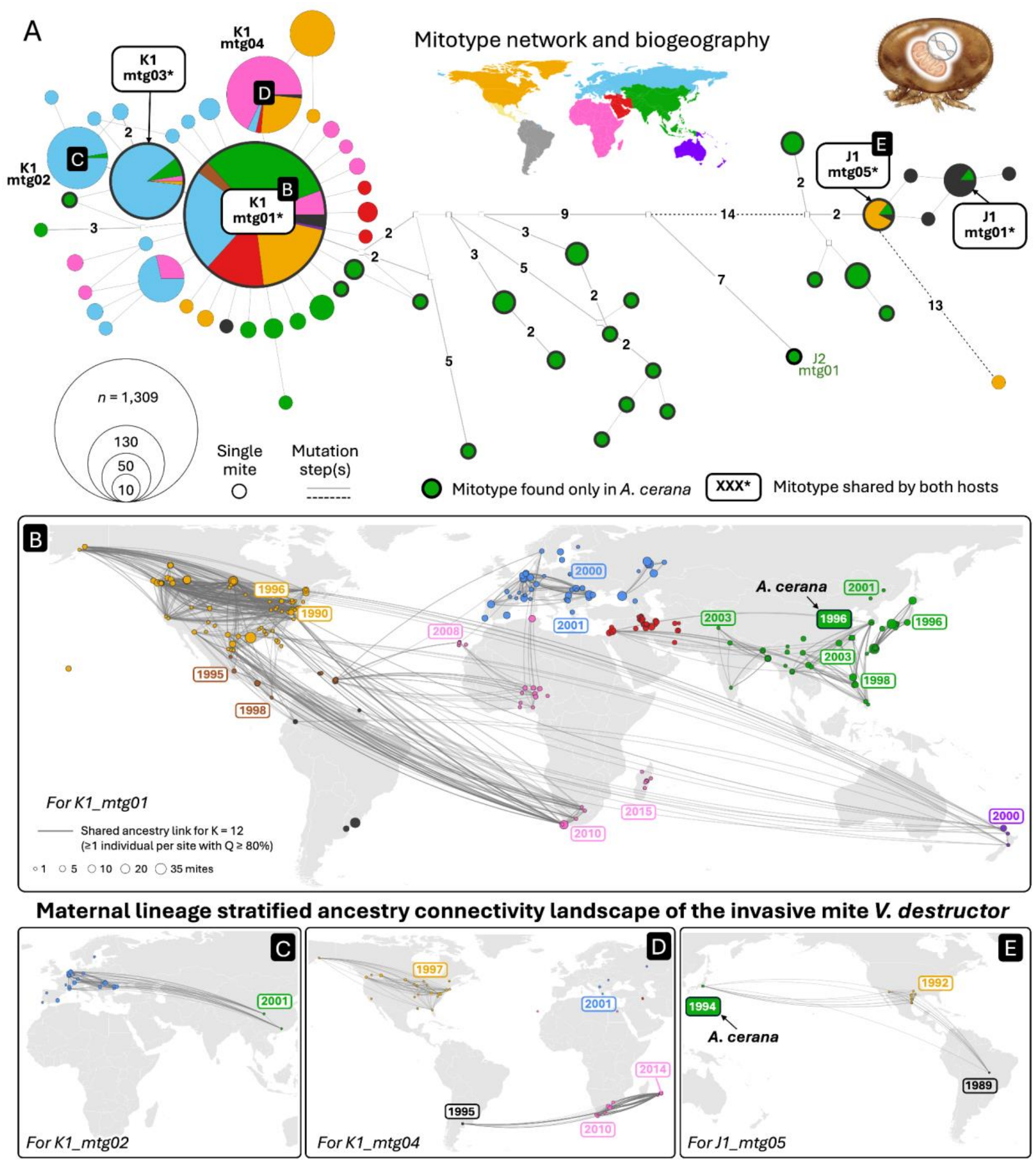
Global maternal diversity in *V. destructor* suggests a complex invasion history with independent host switches and rapid invasive population expansion. Two maternal lineages, K1 and J1, dominate the invasion of *A. mellifera*, yet each includes distinct haplotypes of the complete mitochondrial genome (mitotypes), and the most common ones link distant regions. (A) In the median-joining mitotype network of both lineages (58 mitotypes after strict filtering), rare mitotypes radiate from the dominant K1_mtg01 by a few mutations. This star-shaped topology is a signature of diversification during rapid expansion. Circle size indicates the number of mites, and colors indicate the region of collection (inset map). Asterisks mark mitotypes found on both hosts, and thick outlines mark those found only on *A. cerana*. (B-E) Connectivity maps for the most widespread mitotypes illustrate contrasting transcontinental distributions and spread onto *A. mellifera*. Lines join sites whose mites also share nuclear ancestry (at least one mite above 80% in the same genetic cluster, K = 12), so a line displays shared maternal and nuclear ancestry. Boxed years give the earliest collection in each region. K1 mitotypes are globally widespread, whereas J1 mitotypes were detected only in Asia and the Americas.

Individual mitotypes differed strikingly in their geographic success. Figure 2B-E maps the three most widespread K1 mitotypes and the most widespread J1 mitotype on *A. mellifera*, linking sites where mites belonged to the same nuclear ancestry cluster. Only four mitotypes directly connected sampled Asian native-host populations with the invaded range. K1_mtg01 was by far the most widespread, occurring in 49 countries (*n* = 1,295), with counterparts on *A. cerana* in South Korea (1996), China (2018), and Japan (2020) (Fig. 2B). The more geographically restricted K1_mtg03 still occurred in eight countries, particularly Russia, with native-host counterparts in Vietnam (1998) and China (2018). In contrast, the Japanese mitotypes J1_mtg01 and J1_mtg05 linked *A. cerana* populations from Japan (1994) with early infestation years in Brazil (1989) and the United States (1992-1997), alongside later persistence on the island of Fernando de Noronha (2015).

Other invasive mitotypes lacked counterparts in our sampled native-host populations, leaving their origins unresolved. Some were already present in historical collections, including K1_mtg04 in Argentina (1995) and K1_mtg06 in Great Britain (1997), potentially reflecting diversity from unsampled native sources. Others were rare, geographically restricted, and differed from widespread mitotypes by a few mutations. The star-like network topology (Fig. 2A) is consistent with diversification during rapid population expansion (Fig. S3) ^43^. In line with this, outside Asia and Russia, mitotype richness per country increased over time after accounting for sampling effort (16% per decade, *P* = 0.017). The maternal history of the invasion therefore combines source-traceable host switches, unsampled-source diversity, and post-switch diversification.

Seven mitotypes were detected across multiple biogeographic regions (Fig. 2A). Populations carrying the same mitotype often shared nuclear ancestry (NGSadmix K = 12, Supplementary Text). We identified strong nuclear ancestry affinities among populations sampled at different times, including connections spanning continents and isolated islands (Fig. 2B-E). K1_mtg02 linked populations in Asia and Europe (Fig. 2C), whereas K1_mtg04 connected historical samples from Argentina (1995) with later collections from South Africa (2010) and the Mascarene Islands (2014) (Fig. 2D). These affinities across major natural dispersal barriers are consistent with long-distance introductions through the global beekeeping trade. In contrast, the historical distribution of Japanese mitotypes across the Americas broadly paralleled the progressive expansion of Africanized honey bees ^44^ (Fig. 1A). These contrasting histories suggest that some established populations, such as those of Europe and South Africa, may have acted as secondary bridgehead sources. The closest genetic relatives of a new incursion are not necessarily its nearest neighbors, as shown by Madagascar and the Mascarene Islands.

### Secondary contact brought invasive lineages together within host colonies

To investigate whether differentiated maternal backgrounds could encounter one another after establishment, we examined their co-occurrence from countries down to single colonies. We detected up to seven mitotypes within the United States over time, including two J1 mitotypes found only in 1990s collections (Table S5). Sequencing several mites from a subset of *A. mellifera* colonies (87 colonies, 257 mites) recovered distinct mitotypes within the same colony in Asia, Africa, Europe, and the Americas (Fig. S4). Up to four J1 mitotypes were detected in a single colony on Fernando de Noronha Island (Brazil). Because multiple foundresses can infest the same capped brood cell, such coexistence provides the favorable setting for inter-family mating and admixture.

### Nuclear ancestry differed among invaded regions and shifted within decades

To determine whether the maternal backgrounds distributed across the invaded range remained genetically differentiated after establishment, we examined genome-wide nuclear population structure using principal component analysis and pairwise weighted F_ST_ (Fig. S5 and S6). We recovered the well-established divergence between mites on *A. cerana* and *A. mellifera* ^24,37,38^. Invasive mites also showed consistent lineage-associated and geographic structure (Fig. S5). We then estimated individual nuclear ancestry from genotype likelihoods (Fig. 3A and Fig. S7). We chose K = 12 as a descriptive resolution that separated the divergent maternal lineages and made the most sense in a biogeographical context ^45^. At this resolution, mites on *A. cerana* carried ancestry distinct from invasive populations, except for the J1 lineage and two late-1990s mites from Vietnam and South Korea (Fig. 3B). Other clusters already present in early invasive populations in Western Europe (1997 and 2005) and South Africa (2004) lacked pure Asian representatives, again consistent with unsampled sources.

**Fig. 3:**
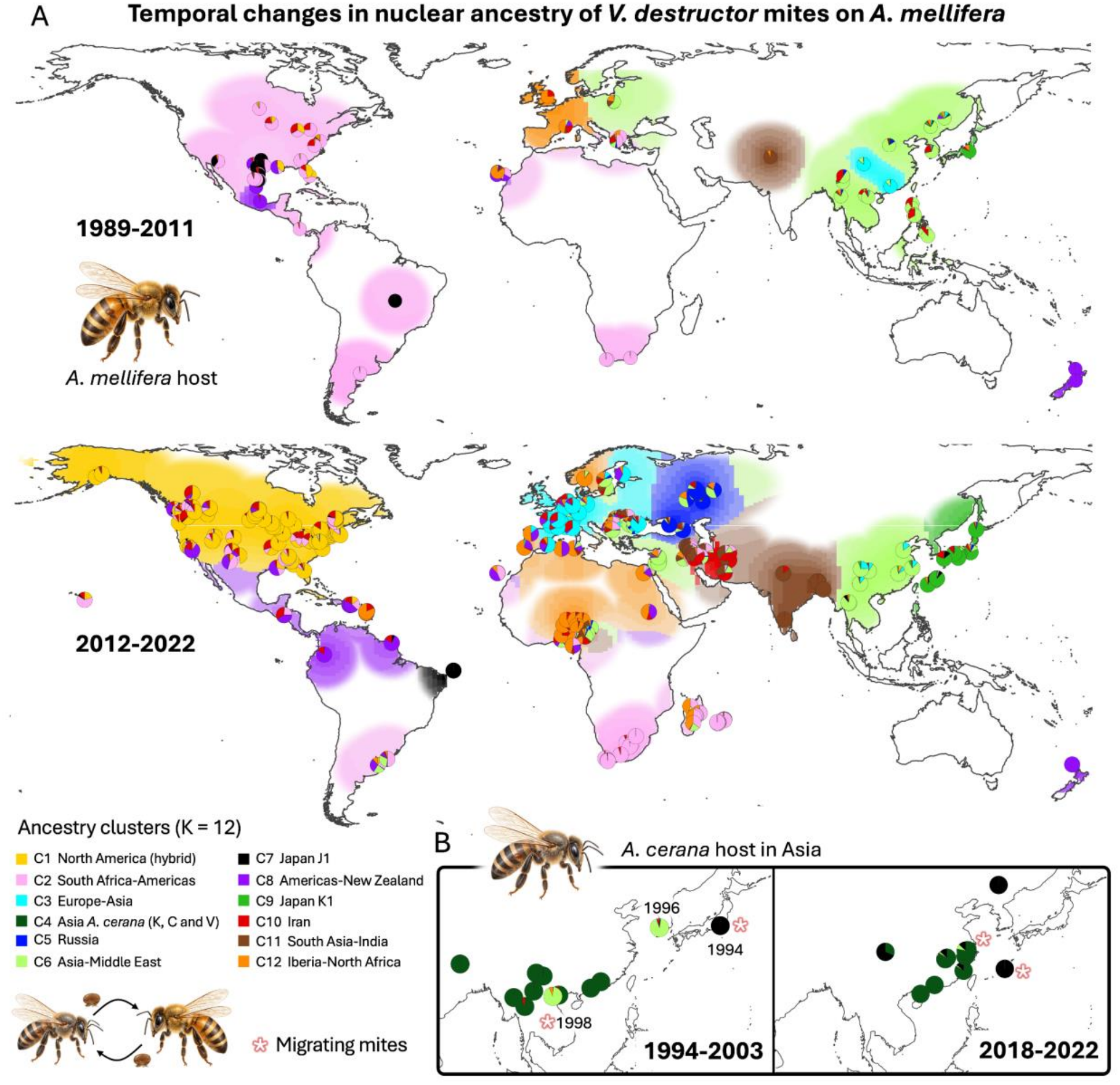
Global nuclear genomes reveal temporal dynamics and biogeographic structure in *V. destructor* invasion. The pandemic on *A. mellifera* is dominated by a few K1 mitotypes, yet LD-pruned, high-quality, genome-wide nuclear SNPs show a temporally shifting invasion rather than a uniform expansion from a single source. Its nuclear ancestry was shaped by Asian source diversity from traceable and unsampled source populations, admixture among mitotypes, and local differentiation. (A) Spatial extrapolations of ancestry coefficients (K = 12) for *V. destructor* on *A. mellifera* compare early historical and recent samples. Pie charts show mean sampled-site ancestry while background surfaces summarize extrapolated regional ancestry. Early first invasive waves showed high genetic similarity to sampled *A. cerana* sources, whereas recent populations show redistribution and differentiation across continents, countries, and islands. (B) At K=12, mites collected from *A. cerana* appear as outgroup ancestry (dark green) except for the J1 lineage (black), with two outliers found in Vietnam and South Korea from the late 1990s. Migrating mites (red faded star) are parasites for which host identity discordance was detected using read counts.

Host mitochondrial reads, recovered as a by-product of single-mite sequencing, could record each mite’s last meal, as confirmed in controlled transfer assays. They matched the field-recorded host in 1,191 of 1,199 confident calls (<u>Fig. S</u>8 and Table S6). Despite host-associated genomic differentiation, two mites collected from *A. cerana* in South Korea (1996) and Vietnam (1998) were genetically similar to invasive K1 mites (Fig. 3B). The Vietnamese outlier carried predominantly *A. mellifera* reads ^24^, which likely explains its invasive-like nuclear ancestry as recent spillback. In contrast, the South Korean outlier showed no such discordance. Three individual mites and one family-pool library collected from *A. cerana* between 1994 and 2018 had *A. mellifera* reads, so the host barrier remains semipermeable after establishment.

Critically, mitochondrial and nuclear histories were frequently decoupled. The globally common K1_mtg01 occurred on distinct nuclear backgrounds in North America, Europe, southern Africa, South America, and Asia. Japanese mitotypes were a notable exception, with 27 of 28 mites collected on *A. mellifera* showing strong assignment (Q ≥ 0.80) to a J1-associated ancestry. The invasion is therefore not simply "K1 everywhere" but a structured metapopulation in which maternal labels only partly describe nuclear ancestry.

In the most extensive sampling period (2012-2022), mite ancestry structure did not map one-to-one onto geography (Fig. S1 and Fig. 3A). In Europe, Africa, and the Middle East, regional differences occurred against a backdrop of distinct native *A. mellifera* lineages (Fig. 1C), imported stocks, and local management histories (Fig. 1D). Within Western Europe, differentiation was especially pronounced in Portugal and Spain, within the native range of *A. m. iberiensis*. Yet the host background alone was also insufficient to explain population differentiation, as France, Belgium, and Switzerland fall largely within the native range of the M-lineage honey bee subspecies but showed distinct mite ancestry. This pattern was consistent with country-level differences in queen importation ^46^ and mite control practices ^32^. Conversely, North America was dominated by one or two ancestry clusters across large distances, consistent with continental-scale migratory beekeeping ^47^, while Hawaii and sedentary resistance-breeding apiaries retained differentiated mite ancestry (Fig. S9). Whether these differences reflect distinct founders, genetic drift in partial isolation, or the host and management landscape cannot yet be disentangled.

To test whether this structure simply reflected founding events, we compared early (1989-2011) and recent (2012-2022) samples within countries (Fig. 3A). While historical sampling was sparser than contemporary sampling, established populations did not all preserve their initial ancestry. The largest change was in the United States, where the ancestry of mites collected in the 1990s was largely replaced in recent samples (total variation distance = 0.72, *P* = 0.001), and a smaller shift occurred in China, within the source region itself (0.36, *P* = 0.041). In contrast, South African mites kept the same ancestry profile between 2004 and 2018 (0.003, *P* = 0.94), suggesting that turnover is not an inevitable outcome of time since establishment. Genome-wide differentiation over time in K1 mites was also higher in the United States than in South Africa (F_ST_ = 0.031 and 0.008; Fig. S10 and Table S7). In Europe, mites retained stronger country-level structure but gained an Asian-linked ancestry cluster that was absent or rare in the few early samples.

### North America became a melting pot for invasive J1 and K1 lineages

Without unadmixed source populations for comparison, genetic similarities among K1-lineage mites could reflect admixture, a shared founding history, or both. This was not the case between the J1 and K1 lineages, which are highly divergent, and unadmixed J1 mites provided a reference. J1 mitotypes largely disappeared from the regions where they were detected early in the invasion, including the United States and South America ^40,48^ (Figs. 2 and 3). The remote Brazilian island of Fernando de Noronha was a notable exception, where an isolated honey bee population established in 1984 ^49^ still carries J1-lineage mites without K1 mites.

The United States (US) offered an exceptional natural experiment where both parental lineages co-existed. *A. mellifera* is not native there ^50^, so mites depend mostly on commercial honey bee stock moved across the country by migratory beekeeping (Fig. 1BC) ^47^. We investigated whether J1-derived nuclear ancestry was completely lost or contributed to contemporary diversity through admixture. Historical US samples included J1 mitotypes collected between 1992 and 1997 with largely unadmixed J1-associated nuclear ancestry (11 of 12 mites above 90%), whereas recent US and Canadian samples were assigned to a largely North America-specific ancestry cluster (91 of 122 and 129 of 168 libraries). Japan offered a second context where J1 mitotypes previously identified on *A. mellifera* in the 1990s ^48^ were absent from our *A. mellifera* samples (n = 120). However, J1 mites still parasitized *A. cerana* in 2019-2020, so contact between K1 and J1 mites could continue there.

To follow J1 ancestry directly, we identified 11,625 genomic sites where J1 mites and European K1 mites carry different alleles. Recent K1-mitotype mites in the US typically carried the J1 allele at 16% of these sites, against less than 1% in historical K1-mitotype mites and in European K1 mites (Fig. 4). These alleles formed J1 tracts of at least 100 kb on all seven chromosomes and covered about 10% of the genome in recent mites, compared with 0.1% in historical ones. ABBA-BABA tests confirmed introgression of J1 alleles into K1 mites (D = 0.62, Z = 35.6; Fig. S11 and Table S8). The North American cluster (Canada and the US) is therefore a hybrid population. Introgression was already visible in K1 mites collected in Florida in 1998 and in Michigan in 2002.

**Fig. 4:**
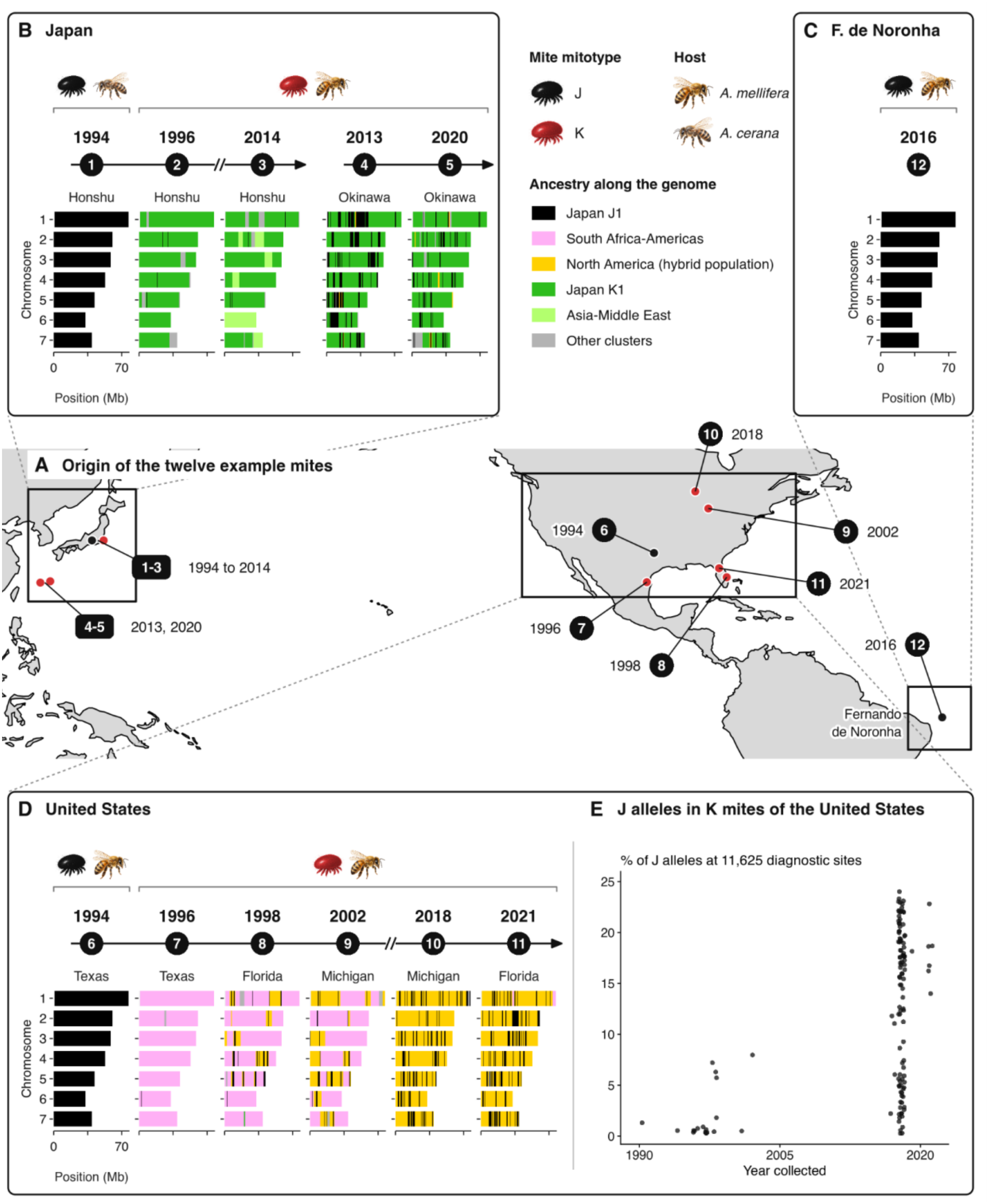
Local ancestry along chromosomes reveals progressive introgression and hybrid origin of North American *V. destructor*. J1 mitotypes disappeared from North America soon after arrival, yet J1 ancestry remained in K1 mites. Local ancestry across the seven chromosomes shows how genomes changed where the two lineages met. (A) Collection sites of twelve example mites, numbered as below. (B) In Japan, a J1 mite from *A. cerana* carries J1 ancestry along its whole genome, whereas K1 mites from *A. mellifera* in Honshu and Okinawa carry K1 regional ancestry, interrupted by short J1 segments in Okinawa. (C) On Fernando de Noronha, where honey bees have been isolated since 1984, a J1 mite collected in 2016 remains unadmixed. (D) In the United States, an early J1 mite and an early K1 mite are almost unadmixed, and the K1 mite carries the founder ancestry shared with South Africa. Mites from 1998 and 2002 are mosaics of this founder ancestry with J1 segments. Recent mites carry a hybrid North American background, with J1 segments standing out. (E) Beyond these examples, the share of J1 diagnostic alleles increased over time in K1-mitotype mites of the mainland United States (n = 131, one per collection).

Chromosomal ancestry profiles revealed the extent of this genomic transformation (Fig. 4D and Fig. S12). Early K1 mites carried the founder ancestry shared with South Africa along whole chromosomes, whereas recent mites carried the North American ancestry along nearly all of their genome. Two isolated populations kept mosaic genomes. In Hawaii, three quarters of the genome still carried the founder ancestry. At the sedentary apiary in Baton Rouge, which has bred mite-resistant honey bees ^51^, blocks of three ancestries alternated and introgression was four times weaker (Figs. S9 and S12).

Local ancestry also assigned some segments of recent US K1 mites directly to the J1 cluster, a conservative subset of the J1 tracts because the North American reference cluster already contains J1 ancestry. These segments were robust to marker and reference choice, with 55 of 121 mites carrying them in all three settings (Fig. S13). They were not randomly distributed and recurred at the same positions across mites and sampling sites, most often at the end of chromosome 2 (Fig. S14). Across the subset of 1,585 mites, local ancestry agreed with genome-wide ancestry in 97% of cases, and it split mites with similar mixed proportions into groups with different chromosomal mosaics (Figs. S15 and S16, and Supplementary text).

Outside North America, Japan was the other country with comparable levels of introgression, where K1 and J1 still coexist (D = 0.42; Z = 13.1). It was highest in the southern islands (Okinawa and Kyushu), where K1-mitotype mites carried the J1 allele at 14 to 18% of the genomic positions (11 apiaries), against 1% in Honshu and Hokkaido (Fig. 4 and Table S9).

### Acaricide resistance alleles sit within introgressed J1 tracts

In the US, the regions of the genome that changed most over time were those carrying J1 tracts, such as on chromosome 5 (Fig. 5AB). Three acaricide resistance alleles were found in this hybrid population. L925I and L925M alter the sodium channel targeted by pyrethroids ^29^, and Y215H alters the octopamine receptor targeted by amitraz ^52^. Each was carried by 28 to 42% of recent US mites genotyped outside the Baton Rouge station, and by none of the mites from the station (Fig. 5C). These alleles were concentrated in the United States and Canada (Fig. 5D and Table S9).

**Fig. 5:**
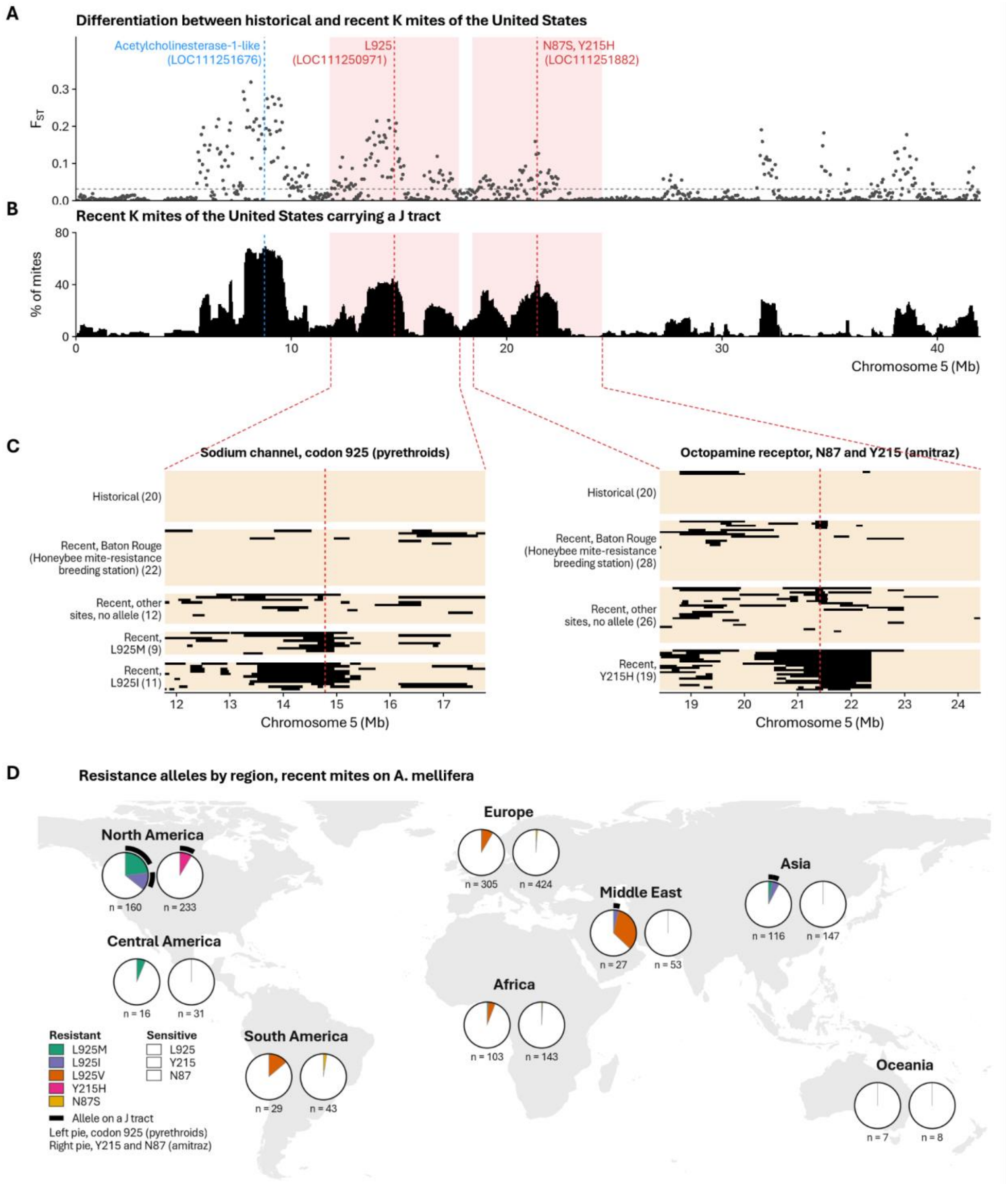
Acaricide resistance alleles lie on introgressed J1 segments. Invasive mites had to respond to acaricide treatments or face elimination. They persisted, and the resistance alleles known for pyrethroids and amitraz lie on chromosome 5, where the genome of US K1 mites changed most as J1 ancestry introgressed. (A) Differentiation between historical (n = 28) and recent (n = 112) US K1-mitotype mites peaks around the sodium channel targeted by pyrethroids (codon 925) and the octopamine receptor targeted by amitraz (codons 87 and 215), and is highest near an acetylcholinesterase gene, a candidate target of coumaphos not linked to resistance so far. Peaks far exceed the 99th percentile of permutations (grey line). (B) J1 tracts are most frequent among recent mites in the same regions, linking this change to introgression. (C) Around both loci, mites genotyped for L925M, L925I, or Y215H mostly carry the allele on a J1 tract (black, one mite per row), whereas historical mites and those from the Baton Rouge breeding station rarely do. (D) J1 ancestry in recent K1 mites and these three alleles are most frequent in North America. Elsewhere, most resistant mites carry L925V or N87S, which never lie on J1 tracts.

The pyrethroid resistance-associated allele L925M fell within an inferred J1 tract in almost every US carrier and most Canadian carriers, compared with a minority of US mites without the allele (Fig. 5CD). These J1 tracts were also among the most common in the genome, a pattern consistent with a partial selective sweep under acaricide treatment. Interestingly, the chromosomal region with the highest levels of J1 introgression includes an acetylcholinesterase gene, the target of another acaricide (coumaphos), although no resistance has been linked to this gene so far ^53^ (Fig. 5AB). Yet no J1-mitotype mite and no mite from *A. cerana* carried the three resistance alleles. Resistance therefore rose on introgressed J1 segments after the invasion. Because admixture alone increases differentiation in these regions, we could not formally test for a selective sweep. In Europe and the Middle East, where no J ancestry was detected in K mites, mites carried another pyrethroid resistance allele, L925V, which never lay on a J1 tract (Fig. 5D). Introgression was therefore not the only route to acaricide resistance.

## Discussion

Parasitic invasions at the interface of managed and wild hosts are among the hardest to stop ^54^. Unlike most livestock, the western honey bee *A. mellifera* can sustain itself without human care ^55^ but was naive to brood-parasitic mites such as *V. destructor*. Because managed and wild colonies interact through swarming, mating, hive drifting, and robbing, the mite-driven health crisis affects both ^17,56^. The host-parasite arms race it triggered has already left evolutionary imprints on several host populations ^57,58^. Therefore, understanding the mite’s global invasive success requires considering the parasite, its hosts, and the beekeepers who try to control it. Our temporal genomic survey revealed how complex a global invasion becomes across the mosaic created by regional variation in this three-way system ^59^. The highly inbred *V. destructor* proved neither genetically uniform across its connected range nor unchanged over time.

The paradox of the success of *V. destructor* despite host-switch founder effects dissolves when viewed across spatial and temporal scales. Variation is sorted locally by inbreeding and founder effects, and redistributed globally by movement and admixture, as expected when multiple introductions occur and populations remain connected ^4,60^. It begins with the host switch itself, after which the boundary between hosts stays open. Modern beekeeping in Asia now brings high densities of managed *A. mellifera* colonies within the range of *A. cerana* ^61,62^, multiplying opportunities for mites to move between hosts. Our genomic data caught mite spillback at the feeding stage in Asia. Whether those mites reproduced and contributed to gene flow remains open, because reproductive success after host transfer depends on both the mite lineage and the recipient host ^41,63^. Regions such as China could be sources of further invasive lineages, given their role in host-switch events with high biodiversity ^23^ and the operational scale of their beekeeping industry ^64^.

The diversity that passed the biological barriers, mostly within the K1 lineage, continued to diversify as the mite spread on *A. mellifera*. How much of it the founders brought and how much radiated afterward cannot be fully disentangled because sampling parasites on *A. cerana* is difficult and their diversity has been altered ^65^. Mites sharing a common maternal and nuclear ancestry across continents and islands point to multiple bridgehead effects ^66^. These bridgeheads differ among invasive maternal lineages and appear to shift over time, so the sources of new mite incursions are not fixed. The mite’s arrival on remote islands protected by import restrictions, such as Reunion Island in 2017, shows that legal trade and smuggling events can carry it past political and geographical barriers.

Despite this connectivity, mites sharing maternal lineages were differentiated in their nuclear ancestry among invaded regions, making maternal ancestry a poor guide to nuclear ancestry ^67^. This suggests that gene flow was neither fast nor constant enough to homogenize the invasion at the global scale, or to offset the different selective regimes the mites encounter. Indeed, differences in beekeeping practices, which range from treatment with hard synthetic acaricides to “Darwinian” selection and are regulated by national policies ^32,68^, as well as differences in host subspecies ^55,69^ expose mites to contrasting pressures. Under these conditions, regions behaved as islands in which mites differentiated rapidly, just as limited transmission lets parasites diverge without any geographic barrier ^70^. Such parallel differentiation combined with a heterogeneous distribution of mitotypes is consistent with the independent origins of pyrethroid-resistance mutations in Europe and the United States ^29^.

Temporal sampling showed that part of this differentiation came from admixture, and not only from founder effects and possible genetic drift in partly isolated populations. Because co-infestation of honey bee colonies was observed repeatedly, encounters between divergent mites are likely common and give them the opportunity to interbreed ^26^. In the Americas and Japan, divergent K1 and J1 mites met and hybridized, leaving K1 mites introgressed with J1 ancestry even where J1 mitotypes became rare ^65^ or disappeared ^71^. A survey of mitotypes alone would have missed this contribution. The J1 segments recurred at the same chromosomal positions across sampling sites, a pattern that genome-wide ancestry proportions did not show. Occasional hybrids between the two types had been detected with eleven microsatellites and were read as exceptions between partly isolated clones ^40^, but whole genomes show how far this introgression went. In North America, these admixed mites continued to move among colonies as migratory beekeeping likely spread them across the continent ^47,72^, ultimately homogenizing mite diversity across most apiaries except sedentary ones. Mixed ancestry was also found on other continents with different starting compositions, but in those cases homogenization formed clusters reflecting certain political boundaries. This was especially striking in Europe, a pattern also seen in humans ^73^.

Introgression appears to have been a key process in the adaptation of North American mites to beekeeping control pressures. There, acaricide treatment likely favored J1 segments carrying resistance alleles, and migratory beekeeping spread them across the continent. These processes left what resembles a partial selective sweep, where the known or candidate target genes of three acaricides lie close to each other. Selection is known to shape where introgressed ancestry persists in hybrid genomes ^74^. This may help explain why mites with a marker of amitraz resistance were found throughout the colonies that collapsed in 2025 ^16^. South Africa offers a contrasting case of beekeeping with little acaricide use. African honey bee subspecies tolerate the mite, and their frequent swarming may further limit mite build-up ^58,75,76^, relaxing the need for treatment. South African mites share one of the K1 founder ancestries of early US mites without any detected J1 ancestry. Without introgression or acaricide pressure, these mites changed very little over time, and none of these resistance alleles appeared in our sampling. However, introgression from the J1 lineage is not a prerequisite since pyrethroid resistance emerged in Europe without it ^29^. Admixture among the more closely related K1 mites may have played a similar role there, as Europe held the highest maternal diversity. In managed hosts, parasite adaptation is shaped by the whole system of husbandry and trade, not by any single population.

In conclusion, the global invasion of *V. destructor* is a recurrently connected metapopulation, not a closed series of founding bottlenecks, and this carries two lessons. The first concerns demographic inference in invasions that involve globally traded species. Classical source reconstruction assumes an orderly sequence of splits, bottlenecks, and migrations that such invasions violate. This can be overcome by worldwide sampling built on international collaboration, including source populations and temporal snapshots. It also provides a practical reference ancestry panel that can flag likely sources and cryptic incursions as they emerge, as in Australia, and a model for other pests such as *Tropilaelaps* mites moving out of Asia ^77,78^. The second lesson concerns controlling parasites at the interface of wild and managed populations. Local control is undermined by connectivity, as shown in mosquitoes, where locally selected insecticide-resistance alleles spread across countries ^79^. The *V. destructor* invasion illustrates that a successful invader can owe as much to the global movement of its host as to its own traits. Its control therefore calls for thinking globally and acting locally.

## Acknowledgments

We thank the many beekeepers, anonymous citizen-science contributors, and volunteer samplers whose generosity made this work possible. We are particularly grateful to the regional collaborators and members of the COLOSS who supplied not only mites but also the local field knowledge required to interpret them: Alison McAfee, Junichi Takahashi, Peter Rosenkranz, Jay D. Evans, Lilia de Guzman, Karina Antunez, Jarkko Routu and Benjamin Conlon. In particular we thank Saori Chappell, Ryo Kirino, Takashi Ikemiya, and Tsuto Arakaki for their support with the experimental beekeeping through the “Honey bee and Coral Project” of the Onna village office at Okinawa. We extend our warmest thanks to Lijun Qiu, Jo Tan, and Miyuki Suenaga, who provided invaluable training and support in high-throughput wet-lab processing. We thank the OKEON team and Prof. Evan Economo for kindly lending the Leica microscope used for morphometric imaging. We are also grateful to the OIST Sequencing Center team, who supported the bulk of our sequencing work. We thank the high-performance computing facilities at the Okinawa Institute of Science and Technology (OIST) and Arizona State University (ASU), which supported the computing analyses of these large-scale genomic datasets. M.A.T. thanks the collaborators who patiently contributed samples, expertise, and feedback at every stage and life event, and her family who stood by this project throughout its long arc. Early-career research carried out across several institutions trying to solve the two-body problem and navigating motherhood is sustained as much by goodwill as by formal funding. The views expressed in this article are those of the authors and do not necessarily represent the views of the U.S. Department of Agriculture or the United States Government.

## Author contributions

Conceptualization: MAT, ASM

Sampling: MAT, TE, MA, AA, MB, ABe, ABr, KC, SDa, BD, AD, PDlR, HD, SDe, UHD, NE, OE, CI, CJ, BL, SJM, MM, GN, DP, MAP, VP, SR, JR, JMKR, NS, EAS, JS, DvE, and ASM.

Methodology: MAT, TE, VK.

Investigation: MAT, TVT, ASM.

Visualization: MAT, TVT, ASM

Funding acquisition: MAT, ASM

Writing – original draft: All co-authors

Writing – review & editing: All co-authors

## Data, code, and materials availability

Raw sequence data and aligned reads have been deposited in the NCBI Sequence Read Archive under BioProject IDs PRJDB9195 and PRJDB11588. Each mite specimen used for the study was processed for sequencing following a destructive workflow. Filtered variant calls, mitochondrial alignments, and other population genetics data are available on Dryad upon publication (DOI 10.5061/dryad.0000000mm). Custom scripts used throughout this analysis are available online at https://maevatecher.github.io/varroa-global-invasion/.

## Declaration of generative AI and AI-assisted technologies in the writing process

The authors wrote the manuscript and used Grammarly, ChatGPT-6, and Claude Opus 5.5 only to assist with English-language editing and formatting, reviewing every suggested change. Codex and Claude Fable 5.2 also assisted in writing and revising analysis and figure code, which the authors initially wrote and ran. Illustrae.co was used to generate placeholder illustrative symbols of honey bees and beekeeping (Figs. 1, 3 and 4) from original photographs taken by the authors. The authors take full responsibility for the final content.

## Supplementary Materials

Materials and Methods

Supplementary Text

Figs. S1 to S16

Tables S1 to S9

References (1–80)

## References

1. Seebens, H. et al. Biological invasions: a global assessment of geographic distributions, long-term trends, and data gaps. Biol. Rev. Camb. Philos. Soc. 100, 2542–2583 (2025).

2. Haubrock, P. J. et al. The spread of non-native species. Biol. Rev. Camb. Philos. Soc. 101, 1197– 1234 (2026).

3. Diagne, C. et al. High and rising economic costs of biological invasions worldwide. Nature 592, 571–576 (2021).

4. Estoup, A. et al. Is there a genetic paradox of biological invasion? Annu. Rev. Ecol. Evol. Syst. 47, 51–72 (2016).

5. Stuart, K. C. et al. Historical museum samples enable the examination of divergent and parallel evolution during invasion. Mol. Ecol. 31, 1836–1852 (2022).

6. Dogantzis, K. A. et al. Post-invasion selection acts on standing genetic variation despite a severe founding bottleneck. Curr. Biol. 34, 1349–1356.e4 (2024).

7. Dlugosch, K. M. & Parker, I. M. Founding events in species invasions: genetic variation, adaptive evolution, and the role of multiple introductions. Mol. Ecol. 17, 431–449 (2008).

8. Fontaine, M. C. et al. Europe as a bridgehead in the worldwide invasion history of grapevine downy mildew, Plasmopara viticola. Curr. Biol. 31, 2155–2166.e4 (2021).

9. McGaughran, A., Rollins, L. A. & Dhami, M. K. Six recommendations when applying genomic tools to invasion biology research. Biol. Invasions 28, 1 (2026).

10. Kim, A. S. et al. Temporal collections to study invasion biology. Mol. Ecol. 32, 6729–6742 (2023).

11. Bieker, V. C. et al. Uncovering the genomic basis of an extraordinary plant invasion. Sci. Adv. 8, eabo5115 (2022).

12. Kołodziejczyk, J. et al. Genomic investigations of successful invasions: the picture emerging from recent studies. Biol. Rev. Camb. Philos. Soc. 100, 1396–1418 (2025).

13. Traynor, K. S., et al. *Varroa destructor*: A Complex Parasite, Crippling Honey Bees Worldwide. Trends Parasitol. 36, 592–606 (2020).

14. Schüler, V. et al. Significant, but not biologically relevant: Nosema ceranae infections and winter losses of honey bee colonies. *Commun*. Biol. 6, 229 (2023).

15. Hasegawa, N. et al. Evolutionarily diverse origins of deformed wing viruses in western honey bees. Proc. Natl. Acad. Sci. U. S. A. 120, e2301258120 (2023).

16. Lamas, Z. S. et al. Viruses and vectors tied to honey bee colony losses. PLoS Pathog. 22, e1013939 (2026).

17. Kohl, P. L. & Rutschmann, B. The wild honeybee population of Europe is in decline: Evidence from monitoring studies. Conserv. Sci. Pract. 8, (2026).

18. Nearman, A. et al. Insights from U.S. beekeeper triage surveys following unusually high honey bee colony losses 2024-2025. Sci. Total Environ. 1003, 180650 (2025).

19. Gray, A. et al. Loss rates of honey bee colonies during winter 2017/18 in 36 countries participating in the COLOSS survey, including effects of forage sources. J. Apic. Res. 58, 479–485 (2019).

20. Grindrod, I. & Martin, S. J. Varroa resistance in Apis cerana: a review. Apidologie (Celle) 54, 14 (2023).

21. Kaise, S. & Hoshiba, H. Revisiting the History of Parasite Conversion of *Varroa destructor* to *Apis mellifera* – the Parasitic Shift Occurred as Early as 1898? Bee World 100, 71–74 (2023).

22. Navajas, M. et al. New Asian types of*Varroa destructor*:a potential new threat for world apiculture. Apidologie (Celle) 41, 181–193 (2010).

23. Lu, Y. et al. Population genomics and historical records support host shift in eastern China by the globally invasive honey bee mite *Varroa*. Mol. Ecol. (2026).

24. Techer, M. A., Roberts, J. M. K., Cartwright, R. A. & Mikheyev, A. S. The first steps toward a global pandemic: Reconstructing the demographic history of parasite host switches in its native range. Mol. Ecol. 31, 1358–1374 (2022).

25. Häußermann, C. K. et al. Reproductive parameters of female *Varroa destructor* and the impact of mating in worker brood of *Apis mellifera*. Apidologie (Celle) 51, 342–355 (2020).

26. Beaurepaire, A. L., Krieger, K. J. & Moritz, R. F. A. Seasonal cycle of inbreeding and recombination of the parasitic mite *Varroa destructor* in honeybee colonies and its implications for the selection of acaricide resistance. Infect. Genet. Evol. 50, 49–54 (2017).

27. Eliash, N. et al. Varroa mites escape the evolutionary trap of haplodiploidy. Nat. Commun. 1–9 (2026).

28. Beaurepaire, A. et al. Genetic diversification of an invasive honey bee ectoparasite across sympatric and allopatric host populations. Infect. Genet. Evol. 103, 105340 (2022).

29. Millán-Leiva, A. et al. Mutations associated with pyrethroid resistance in the honey bee parasite *Varroa destructor* evolved as a series of parallel and sequential events. J. Pest Sci. https://doi.org/10.1007/s10340-020-01321-8 (2021) doi:10.1007/s10340-020-01321-8.

30. Nganso, B. T. et al. Low fertility, fecundity and numbers of mated female offspring explain the lower reproductive success of the parasitic mite *Varroa destructor* in African honeybees. Parasitology 145, 1633–1639 (2018).

31. Mondet, F. et al. Honey bee survival mechanisms against the parasite *Varroa destructor*: a systematic review of phenotypic and genomic research efforts. Int. J. Parasitol. 50, 433–447 (2020).

32. Brodschneider, R. et al. Spatial clusters of Varroa destructor control strategies in Europe. J. Pest Sci. (2004) 96, 759–783 (2023).

33. Guichard, M., von Virag, A., Droz, B. & Dainat, B. Do Varroa destructor (Acari: Varroidae) mite flows between Apis mellifera (Hymenoptera: Apidae) colonies bias colony infestation evaluation for resistance selection? J. Insect Sci. 24, (2024).

34. Beaurepaire, A. L. et al. Population genetics of ectoparasitic mites suggest arms race with honeybee hosts. Sci. Rep. 9, 11355 (2019).

35. Moro, A. et al. Adaptive population structure shifts in invasive parasitic mites, *Varroa destructor*. Ecol. Evol. 11, 5937–5949 (2021).

36. Chiu, Y.-F. et al. Genome-wide SNPs show hybridization of Varroa mites from different Apis hosts in Vietnam and Taiwan. Apidologie (Celle) 54, 25 (2023).

37. Zheng, H. et al. Genomic signatures underlying the oogenesis of the ectoparasitic mite Varroa destructor on its new host Apis mellifera. J. Adv. Res. 44, 1–11 (2023).

38. Nguyen, T. T. H., Su, Y.-C. & Cronin, A. L. Varroa mites exhibit strong host fidelity despite spatial desegregation of mite and host species in Vietnam. Apidologie (Celle) 56, 1–13 (2025).

39. Roberts, J. M. K., Anderson, D. L. & Tay, W. T. Multiple host shifts by the emerging honeybee parasite, Varroa jacobsoni. Mol. Ecol. 24, 2379–2391 (2015).

40. Solignac, M., et al. The invasive Korea and Japan types of *Varroa destructor*, ectoparasitic mites of the Western honeybee (*Apis mellifera*), are two partly isolated clones. Proc. Biol. Sci. 272, 411–419 (2005).

41. Lin, Z. et al. Population genetics and host specificity of *Varroa destructor* mites infesting eastern and western honeybees. J. Pest Sci. (2004) 94, 1487–1504 (2021).

42. Anderson, D. L. & Trueman, J. W. *Varroa jacobsoni* (Acari: Varroidae) is more than one species. Exp. Appl. Acarol. 24, 165–189 (2000).

43. Excoffier, L., Foll, M. & Petit, R. J. Genetic consequences of range expansions. Annu. Rev. Ecol. Evol. Syst. 40, 481–501 (2009).

44. Calfee, E., Agra, M. N., Palacio, M. A., Ramírez, S. R. & Coop, G. Selection and hybridization shaped the rapid spread of African honey bee ancestry in the Americas. PLoS Genet. 16, e1009038 (2020).

45. Meirmans, P. G. Seven common mistakes in population genetics and how to avoid them. Mol. Ecol. 24, 3223–3231 (2015).

46. Henriques, D. et al. High sample throughput genotyping for estimating C-lineage introgression in the dark honeybee: an accurate and cost-effective SNP-based tool. Sci. Rep. 8, 8552 (2018).

47. Marcelino, J. et al. The movement of western honey bees (Apis mellifera L.) among U.s. states and territories: History, benefits, risks, and mitigation strategies. Front. Ecol. Evol. 10, 850600 (2022).

48. de Guzman, L. I., Rinderer, T. E. & Stelzer, J. A. DNA evidence of the origin of Varroa jacobsoni Oudemans in the Americas. Biochem. Genet. 35, 327–335 (1997).

49. Brettell, L. E. & Martin, S. J. Oldest Varroa tolerant honey bee population provides insight into the origins of the global decline of honey bees. Sci. Rep. 7, 45953 (2017).

50. Carpenter, M. H. & Harpur, B. A. Genetic past, present, and future of the honey bee (*Apis mellifera*) in the United States of America. Apidologie (Celle) 52, 63–79 (2021).

51. Danka, R. G., Harris, J. W. & Dodds, G. E. Selection of VSH-derived “Pol-line” honey bees and evaluation of their Varroa-resistance characteristics. Apidologie (Celle) 47, 483–490 (2016).

52. Rinkevich, F. D., Moreno-Martí, S., Hernández-Rodríguez, C. S. & González-Cabrera, J. Confirmation of the Y215H mutation in the β2 -octopamine receptor in Varroa destructor is associated with contemporary cases of amitraz resistance in the United States. Pest Manag. Sci. 79, 2840–2845 (2023).

53. Vlogiannitis, S. et al. Reduced proinsecticide activation by cytochrome P450 confers coumaphos resistance in the major bee parasite *Varroa destructor*. Proc. Natl. Acad. Sci. U. S. A. 118, e2020380118 (2021).

54. Wells, K. & Flynn, R. Managing host-parasite interactions in humans and wildlife in times of global change. Parasitol. Res. 121, 3063–3071 (2022).

55. Meixner, M., et al. Honey bee evolution. in Sustainable Honey Bee Breeding: A Scientific Guide for Future Beekeeping 3–24 (Springer Nature Switzerland, Cham, 2025).

56. Warner, S. et al. A scoping review on the effects of Varroa mite (Varroa destructor) on global honey bee decline. Sci. Total Environ. 906, 167492 (2024).

57. Mikheyev, A. S., Tin, M. M. Y., Arora, J. & Seeley, T. D. Museum samples reveal rapid evolution by wild honey bees exposed to a novel parasite. Nat. Commun. 6, 7991 (2015).

58. Grindrod, I. & Martin, S. J. Parallel evolution of Varroa resistance in honey bees: a common mechanism across continents? Proc. Biol. Sci. 288, 20211375 (2021).

59. Thompson, J. N. The Geographic Mosaic of Coevolution. University of Chicago Press https://press.uchicago.edu/ucp/books/book/chicago/G/bo3533766.html (2005).

60. Rius, M. & Darling, J. A. How important is intraspecific genetic admixture to the success of colonising populations? Trends Ecol. Evol. 29, 233–242 (2014).

61. Visick, O. D. & Ratnieks, F. L. W. Density of wild honey bee, Apis mellifera, colonies worldwide. Ecol. Evol. 13, e10609 (2023).

62. Asian Beekeeping in the 21st Century. (Springer, Singapore, Singapore, 2018).

63. Li, W., Wang, C., Huang, Z. Y., Chen, Y. & Han, R. Reproduction of distinct *Varroa destructor* genotypes on honey bee worker brood. Insects 10, 372 (2019).

64. Zheng, H., Cao, L., Huang, S., Neumann, P. & Hu, F. Current status of the beekeeping industry in China. in Asian Beekeeping in the 21st Century 129–158 (Springer Singapore, Singapore, 2018).

65. Ogihara, M. H., Yoshiyama, M., Morimoto, N. & Kimura, K. Dominant honeybee colony infestation by *Varroa destructor* (Acari: Varroidae) K haplotype in Japan. Appl. Entomol. Zool. (Jpn.) 55, 189– 197 (2020).

66. Bertelsmeier, C. & Keller, L. Bridgehead effects and role of adaptive evolution in invasive populations. Trends Ecol. Evol. 33, 527–534 (2018).

67. Toews, D. P. L. & Brelsford, A. The biogeography of mitochondrial and nuclear discordance in animals. Mol. Ecol. 21, 3907–3930 (2012).

68. Gratzer, K., Musalkova, V. & Brodschneider, R. How science supports honey bees: Identification of research on best practices in beekeeping. Insects 16, 1025 (2025).

69. Fikere, M., Ryals, D. K., Paterson, A. H. & Harpur, B. A. Nationwide tracking of A-lineage spread in western honey bees using haplotype sharing, local ancestry mapping, and migration inference. Ecol. Evol. 16, e74574 (2026).

70. Koop, J. A. H., DeMatteo, K. E., Parker, P. G. & Whiteman, N. K. Birds are islands for parasites. Biol. Lett. 10, 20140255 (2014).

71. de Guzman, L. I., Rinderer, T. E. & Stelzer, J. A. Occurrence of two genotypes of *Varroa jacobsoni* Oud. in North America. Apidologie (Celle) 30, 31–36 (1999).

72. Peck, D. T. & Seeley, T. D. Mite bombs or robber lures? The roles of drifting and robbing in *Varroa destructor* transmission from collapsing honey bee colonies to their neighbors. PLoS One 14, e0218392 (2019).

73. Leslie, S. et al. The fine-scale genetic structure of the British population. Nature 519, 309–314 (2015).

74. Schumer, M. et al. Natural selection interacts with recombination to shape the evolution of hybrid genomes. Science 360, 656–660 (2018).

75. Pirk, C. W. W., Strauss, U., Yusuf, A. A., Démares, F. & Hannelie Human. Honeybee health in Africa—a review. Apidologie (Celle) 47, 276–300 (2016).

76. Strauss, U., Dietemann, V., Human, H., Crewe, R. M. & Pirk, C. W. W. Resistance rather than tolerance explains survival of savannah honeybees (Apis mellifera scutellata) to infestation by the parasitic mite Varroa destructor. Parasitology 143, 374–387 (2016).

77. Williams, G. R. et al. Tropilaelaps mercedesae: rapid geographic expansion in a novel honey bee host. Trends Parasitol. 0, (2026).

78. Idrissou, F. O., Huang, Q., Yañez, O. & Neumann, P. International beeswax trade facilitates small hive beetle invasions. Sci. Rep. 9, 10665 (2019).

79. Anopheles gambiae 1000 Genomes Consortium et al. Genetic diversity of the African malaria vector Anopheles gambiae. Nature 552, 96–100 (2017).

80. Dogantzis, K. A. et al. Thrice out of Asia and the adaptive radiation of the western honey bee. Sci. Adv. 7, eabj2151 (2021).

