## Supplementary Material and Figures for "Parasite evolution across the global beekeeping mosaic"

Corresponding author: maeva.angelique.techer@gmail.com


**The PDF file includes:**

- Materials and Methods
- Supplementary Text
- Figs. S1 to S16
- Captions for Tables S1 to S9
- References

**Other Supplementary Materials for this manuscript include the following:**

- Tables S1 to S9 (Excel file)

### Materials and Methods

#### A globally distributed *Varroa* sampling effort:

To capture the genetic diversity of *Varroa spp.* mites across both their native and invaded ranges and hosts, we coordinated a global sampling effort spanning 418 sites in 61 countries on six continents (Fig. 1).

*1. Sampling distribution and field methods:* Modern collections were obtained between 2016 and 2021 through a broad international network, including COLOSS (prevention of honeybee COlony LOSSes, www.coloss.org) members, professional and amateur beekeepers, citizen scientists, and anonymous contributors to nationwide surveys (e.g., Mite-o-thon). This design provided geographic coverage across the mite’s invasive range and regions historically underrepresented in *Varroa* surveys.

Each collection met three minimum requirements for inclusion: a reported parasitized host species identity, sampling origin (single colony, single individuals, or pooled apiaries), and geographic locality. Collections were defined as the primary sampling unit and most commonly corresponded to mites from a single infested honey bee colony in the same tube. A subset of collections (4.7%, Table S1) contained mites pooled from multiple colonies within the same apiary. Most collections (88.4%) contained at least two mites, with some exceeding 100 mites, reflecting local infestation levels at the time of sampling. Sampling locations were reported with exact geographic coordinates when available. When exact coordinates were unavailable or sensitive, approximate locality centroids were assigned to retain geographic resolution while protecting contributors or locality information that was incomplete. Contextual information, such as colony health status, host resistance status, and contributor notes, was recorded when available and summarized in Table S1.

We primarily targeted adult female *V. destructor* because these mites are the fully sclerotized, dispersing, and reproductive stage most commonly seen and collected. In a subset of collections, males and immature stages were also obtained. Mites were collected alive and preserved in at least 70% ethanol in the field using locally available techniques (e.g., tweezers/brush, icing-sugar roll, or ethanol wash, following standard protocols [1]). Collections were made in experimental apiaries by local scientists, or in private colonies by volunteer beekeepers. In the native range, mites were collected by local researchers who are co-authors of this study, or came from the historical collection gathered by D. L. Anderson (CSIRO). Ethanol-preserved mites were shipped to the Okinawa Institute of Science and Technology, after their import into Japan as dead mite specimens was approved by the Animal Quarantine Service (Ministry of Agriculture, Forestry and Fisheries), where they were taxonomically verified, cataloged, stored at -80 °C, and processed for morphological and molecular analyses.

*2. Historical samples and recent invasions:* To extend the temporal resolution of the dataset and capture the early-stage invasion, we obtained two complementary sources of material. For long-established invasions, we acquired historical *Varroa spp.* specimens collected during independent surveys between 1989 and 2017 and preserved in at least 70% ethanol at −20 °C or at room temperature. These archival collections allow direct comparison between early-invasion mites and modern populations sampled from the same regions decades later (for example, mites kept at Texas A&M University in the 1990s are now compared with our 2016-2021 USA sampling). For recent and ongoing invasions, our modern sampling effort itself provided early-stage material from Reunion Island, Mauritius, and Madagascar, where mites were collected near the time of their first arrival on *A. mellifera*. Historical collections originated from a range of published and unpublished studies addressing diverse biological questions: 1) taxonomy and Varroa host breadth [2,3], 2) Varroa mitochondrial diversity [4–6], 3) spread of Africanized honey bees, 4) virus origin and distribution [7,8]. Because preservation conditions varied, we assessed DNA quality during preliminary molecular processing. Historical mites preserved for extended periods at room temperature were often highly degraded, yielded low DNA amounts, and were excluded from downstream genomic analyses when quality was insufficient (e.g., 1989: PH01; 2004: BR01).

*3. Collections and taxonomic scope:* In total, we obtained 1,523 *Varroa* mite collections, including mites from single-infested honey bee colonies (n = 1,419), single-infested cells or adult bees (n = 33), and pooled-infested colonies (n = 71) (Table S1). While *V. destructor* was the focal species, we also obtained mites representing all currently recognized species of the genus (*V. jacobsoni*, *V. rindereri*, *V. underwoodi*) as well as unclassified *Varroa spp.* Similarly, although *A. mellifera* was our focal host species, we obtained mites from various known *Apis* hosts (Table S1).

#### Sequencing strategy: balancing geographic coverage and within-colony resolution

To assess the global genetic diversity and structure of *V. destructor* invasive populations post-switch, we used two complementary sequencing strategies. First, a stratified strategy was used to maximize geographic and host coverage for global population-genomic analyses. Whenever possible, one adult female mite was randomly selected from each collection for morphometric measurements and whole-genome sequencing. If sequencing failed, an additional biological replicate from the same collection was processed. This one-mite-per-collection design follows population genomic best practices to reduce allele frequency bias from non-independent sampling within colonies and maximize the number of independent populations represented in the dataset.

Second, we individually sequenced multiple mites from selected collections to characterize within-colony maternal diversity. After mitotype filtering, the densely sampled subset comprised 105 female mites from 12 collections recorded as single *A. mellifera* colonies across six geographic regions, with 7 to 10 mites per colony. This dense within-colony sampling enabled direct testing of multi-lineage co-infestation, which is undetectable under the stratified design.

#### High-throughput whole-genome sequencing of *Varroa* mites

To generate single-mite whole-genome data at scale, we used the standardized extraction and library-preparation pipeline previously developed for *Varroa* in our laboratory [9].

Genomic DNA was extracted from individual mites as follows: The snap-frozen whole body was prepared using a sterile pestle (*Fisherbrand™*) in a 1.5 mL tube (*© Eppendorf*), immersed in liquid nitrogen for 20 s. After homogenization, half of the resulting powder was processed using the QIAamp DNA Micro Kit (*© Qiagen, Japan*) with a final elution volume of 15 μL. Extracted DNA was quantified using a Qubit™ 4 Fluorometer and the dsDNA HS Assay Kit (*Invitrogen™*). To assess DNA integrity and fragmentation, we randomly evaluated 5% of samples per country using the 4200 TapeStation with the genomic DNA ScreenTape Assay (*Agilent Technologies*).

Whole-genome libraries were prepared from each mite using the Nextera XT DNA Library Preparation Kit (*Illumina ®*) with the recommended input DNA. Library size distributions were randomly assessed for 10% of libraries per 96-well plate by visualization on a 1% agarose gel. Cleaning and size selection were performed with CA-magnetic beads (*Dynabeads® MyOne Carboxylic Acid, Invitrogen*) and 11-11.5% PEG 6000 (*Sigma-Aldrich © LLC*). We used the automated liquid handler, the Biomek FXP (*Beckman Coulter*), to standardize high-throughput size selection in 96-well plates. Library concentrations were measured using Quant-iT™ PicoGreen™ dsDNA Assay Kits (*Invitrogen™*), and final library size distributions were assessed on a Bioanalyzer with the High Sensitivity DNA kit (*Agilent Technologies*). Finally, libraries were pooled equimolarly and sequenced with PE150 flow cells on HiSeq 4000 (before 2019) and NovaSeq 6000 (*Illumina ®*) at the OIST sequencing center. Target sequencing depth per sample was approximately 5x, corresponding to ~2 Gb of sequence data per library. The realized mean nuclear depth across retained *de novo* libraries was 5.5x.

For our stratified sequencing (one mite per collection), the initial success rate was 91.1%. By sequencing additional biological replicates when necessary, we increased the overall success rate to 97.2%. For 103 collections, we successfully sequenced at least two mites (n = 298), of which 87 were recorded as single colonies (n = 257 mites). In total, we sequenced 1,764 *Varroa* mite libraries *de novo,* but excluded 130 that failed initial read quality control, showed contamination, or had a high rate of missing data (Table S2). After the additional depth and missingness filters applied to the analysis datasets, 1,504 *de novo* libraries were retained. Together with 378 publicly available libraries these constitute the 1,882 sample genus-wide dataset. All new sequence data and associated BioSamples accessions are available on NCBI under the BioProject PRJDB11588.

#### Reference *Varroa spp.* genomic datasets from NCBI

To strengthen native-source resolution and to characterize host-derived DNA, we incorporated 378 publicly available *Varroa* WGS datasets alongside our *de novo* sequencing (Tables S2 and S3). These included 63 single-mite genomes from *V. destructor* and *V. jacobsoni*, from both new and original hosts, *A. mellifera* and *A. cerana,* generated with the same workflow under the BioProject PRJDB9195 [10]. We also used single-mite genomes from pedigree (n = 223, PRJNA794941) [11] and metagenomics surveys (n = 13, PRJNA973130) [12]. Finally, we used pooled mite WGS data generated from single *V. destructor* families from both original and novel hosts (n = 79, PRJNA623528) [13].

#### Read mapping and variant calling on host-parasite reference genomes

To compare *Varroa spp.* and host signals uniformly across our globally distributed dataset, we developed a single read-mapping and variant-calling pipeline that was applied identically to all *de novo* and reference samples. Raw paired-end reads were adapter-trimmed and quality-filtered with fastp 0.23.4 using automatic adapter detection and a minimum retained read length of 50 bp. Trimmed *Varroa* reads were mapped to the chromosome-length and mitochondrial reference of *V. destructor* (Vdes 3.0 GCF_002443255.2 and NC004454.2) [14,15] using BWA-MEM2 2.2.1 with read-group information and Illumina/Nextera library labels. Alignments were converted to BAM, coordinate-sorted, and indexed with SAMtools 1.21, and duplicate reads were removed using Picard 2.25.1 `MarkDuplicates`. Mapping depth and alignment statistics were summarized with SAMtools `depth` and `flagstat` for the whole reference, the seven chromosome-length scaffolds, and the mitochondrial genome.

We called nuclear SNPs jointly across sequenced and reference *Varroa spp.* samples using a parallelized FreeBayes under a diploid model (--ploidy 2), with no population priors, minimum mapping quality 20, minimum base quality 5, minimum coverage 8, coverage capped at 100, and evaluation of the five best-supported alternate alleles per site. The merged, unfiltered callset contained 139.60M variant records across the chromosome-length scaffolds and other retained reference regions. After normalization with MNPs atomization and preliminary filtering, the merged callset contained 171.15M variant records.

From this initial variant callset, we constructed two filtered datasets for complementary analyses with VCFtools 0.1.16. A broad genus-wide *Varroa* dataset retained 1,882 individuals and 41.42M biallelic SNPs after requiring minimum mean depth ≥ 7, maximum mean depth ≤ 25, site quality ≥ 30, minor allele count ≥ 1, and genotypes called in at least 80% of libraries. A focal *V. destructor* nuclear population-genomic dataset was further restricted to 1,585 libraries (1,506 single adult females and 79 single-family pools) with low missingness and minimum coverage ≥ 2×. The focal dataset focused on the seven chromosome-length scaffolds, retaining 6.54M biallelic SNPs under the same filters.

#### Whole mitochondrial genome analysis and mitotype assignment

To resolve maternal lineages and identify the *A. cerana* sources of invasive *A. mellifera* populations, we generated complete mitogenomes for every successfully sequenced mite and used the consensus FASTA sequences and resulting alignments to define mitotypes.

We called *Varroa* mitochondrial variants from reads mapped to the *V. destructor* mitogenome (NC004454.2) using FreeBayes 1.3.6 under a haploid model (minimum mapping quality 20, minimum base quality 10, at least three alternate observations, coverage capped at 400) and normalized the mitochondrial VCF with BCFtools. We filtered mitochondrial VCFs with VCFtools and BCFtools to retain high-quality variants (depth ≥ 8, site quality ≥ 30) and to remove problematic indel representations. Individual mitochondrial consensus sequences were generated with bcftools `consensus`, using missing-data codes where read support was insufficient.

Consensus sequences were aligned with Clustal Omega 1.2.3 (default parameters) in Geneious 2026.0.2, and the alignment was manually curated to correct misaligned indels and to identify individuals with sequencing-error signatures (e.g., isolated singleton variants at low-coverage sites and unexpected polymorphism patterns), which were excluded from downstream mitotype assignment to avoid spurious lineage calls. Mitogenome types were assigned from the curated haplotypes. Strict filtering required genotype depth ≥8 reads, site quality ≥30 and complete genotype calls, retaining 216 mitochondrial SNPs across 1,868 *V. destructor* libraries and resolving 75 mitotypes, including 47 within K1. To assess sensitivity to filtering, we also examined initial variant calls without additional depth or site-quality thresholds, requiring ≥80% genotype calls per site and ≤20% missing genotypes per sample, and a permissive dataset requiring depth ≥4 reads, site quality ≥20, ≥90% genotype calls per site and ≤10% missing genotypes per sample. All three datasets required a minor allele count ≥1. The initial and permissive datasets retained 283 and 251 SNPs, respectively, before network-specific masking. To anchor our whole-mitogenome assignments to the established *Varroa* mitotype literature, we cross-referenced our mitotypes against the repertoire of *cox1*, *cox3*, *atp6*, and *cytb* concatenated sequences reviewed or newly described in previous studies [4,10]. We then extended the prior naming, in which our whole-mitogenome data resolved subtypes not visible at single-marker resolution, as recommended in good practice for *Varroa* molecular research.

To reconstruct relationships among 133 mitotypes across the *Varroa* genus, we generated a reduced alignment retaining one representative individual per mitotype using a custom R workflow with the ape package. We then inferred a maximum-likelihood phylogeny in IQ-TREE 3.0.1 [16] with automatic substitution-model selection (-m MFP), 1,000 ultrafast bootstrap replicates (-B 1000), and 1,000 SH-aLRT replicates (-alrt 1000). The resulting tree was visualized in R with `ggtree` and in FigTree v1.4.4, with tips colored by *Varroa* species and host association. To resolve relationships among individual mitotypes within the K1 and J1 lineages and to identify *A. cerana* source haplotypes for invasive *A. mellifera* mites, we constructed a median-joining network in PopART v1.7 [17]. Mitotypes were colored by host species, country, and invasion stage to assess source-sink patterns and the geographic distribution of derived haplotypes.

We counted observed K and J lineage mitotypes among mites collected from *A. mellifera*, separately under strict and permissive filtering. For each country outside Asia and Russia (where the host switch occurred and the arrival of the mite on *A. mellifera* cannot be exactly dated), we counted the mitotypes detected on *A. mellifera* and related this count to the time between the first report of the mite and sampling, using a quasi-Poisson regression with a log link including elapsed time in decades and the natural logarithm of the number of sequenced libraries as covariates. The comparison comprised 44 countries and territories and 1,121 libraries, including 22 family pools. The effect is reported as the percent change in richness per decade with its 95% confidence interval.

#### Metagenomic host-species assignment

To validate field-recorded host associations directly from the parasite, we used host-derived DNA recovered as a by-product of single-mite whole-genome sequencing. Because *Varroa* mites feed on host tissues, host DNA can be recovered from whole-mite extractions [10]; we therefore targeted mitochondrial DNA, which is more abundant than nuclear host DNA, to assign the host species.

*1. Host species assignment:* Raw *Varroa* whole-body reads were screened with two parallel Bowtie2 2.5.4 alignments to assess host identity at different levels of taxonomic resolution and to cross-validate the resulting calls. The first alignment used a combined *Apis* mitochondrial reference, allowing reads to be assigned across the full host range of the genus *Varroa*. This reference contained mitogenomes for *A. mellifera* (NC001566.1) [18], *A. cerana* (NC014295), *A. dorsata* (NC037709), *A. laboriosa* (NC036155), *A. florea* (NC021401), *A. koschevnikovi* (AP017643), *A. nuluensis* (NC036235), *A. nigrocincta* (NC038114), and *A. andreniformis* (NC039709). The second alignment used a focal two-species reference containing only *A.*

*mellifera* and *A. cerana*, the two hosts on which all known *V. destructor* host-switch events have occurred. Including multiple *Apis* mitogenomes in the first reference avoided forcing all host reads into *A. mellifera* or *A. cerana* when mites may have been collected from, or contaminated by, other *Apis* hosts; the second reference provided higher-resolution read counts for the focal-host comparison most relevant to invasion analyses.

For both alignments, reads were retained at mapping quality $\geq 20$ with SAMtools and counted by mitochondrial reference. Each mite was assigned to the *Apis* species receiving the largest read count in each run, and the assignment was marked as confident only when the best-supported host led the second by at least 20 reads. We then compared host calls between the two runs: mites with congruent assignments were retained as high-confidence host calls, while mites with discordant assignments were flagged for manual review and, when the discordance could not be resolved, downgraded to low-confidence or unassigned. Finally, we compared molecular host assignments with field-recorded host identities using alluvial/river plots in R, allowing us to visualize concordant host records, molecular corrections, and uncertain cases across the dataset.

*2. Experimental host-transfer validation*: To test whether the mite-derived host-mtDNA signal tracks the current feeding host rather than the original host of the sampled mite, we conducted a small-scale host-transfer experiment in our experimental apiary at OIST in 2020, in collaboration with the “Honey bee and Coral Project” of Onna-son. Since infestation levels of *A. cerana* colonies are very low, we could obtain fewer than 10 mites (Ac) from this host species. In parallel, we collected mites from our *A. mellifera* (Am) colonies. We paired them with late-larval-stage host workers (collected before cell capping from the new host hive) for a 24-hour feeding period that also allowed us to monitor the female mites' reproductive activity. Each mite-and-larva pair was placed in a size-00 gelatin capsule and incubated in complete darkness at standard *Apis* in vitro rearing conditions [19]. The treatment design comprised same-species controls (Ac > Ac, artificial transfer to a different *A. cerana* colony) and cross-host transfers (Ac > Am, Am > Ac). After 24 hours, mites were retrieved, preserved in 70% ethanol, and sequenced as part of our standard pipeline.

In total, nine individual mites were sequenced across these treatments. The most informative samples for validation were the two cross-host-transfer pairs: mites originating from *A. mellifera* and transferred onto *A. cerana* (DRR293526, DRR293527), and mites originating from *A. cerana* and transferred onto *A. mellifera* (DRR293528, DRR293529). These mites were compared with control *A. cerana* mites feeding on the same host larva (DRR293522, DRR293523, DRR293524, DRR293525, DRR293530). For these mites, any disagreement between the original-host context and the molecular host-read assignment was not interpreted as a sampling error; instead, the host-derived mitochondrial signal was read as evidence of the mite's most recent feeding host. This design allowed us to test directly whether mite-derived host-mtDNA assignments track the current host at the time of collection rather than the host from which the mite originated.

#### Nuclear population structure and ancestry inference

To test whether hybridization occurred or is occurring and to resolve the global structure of *V. destructor* on its new host, we inferred genome-wide ancestry from the focal *V. destructor* nuclear SNP dataset. The seven chromosome-length scaffolds of the Vdes 3.0 assembly were converted to PLINK format with VCFtools. The 1,585 libraries VCF was filtered at minor allele frequency (MAF) $\geq 0.01$ and linkage disequilibrium (LD) pruned in PLINK using a 50-SNP window, 10-SNP step, and an $r^2$ threshold of 0.2. PCA was performed in PLINK on 22,036 LD-pruned SNPs and visualized in R.

Ancestry proportions were inferred from genotype likelihoods using NGSadmix across K values from 1 to 30, with an MAF threshold of 0.01 and 10 replicate runs at each K. For each K, we retained the replicate with the highest final log-likelihood. For biological interpretation, we selected the K value that best separated known native source populations and recurrent invasive clusters, while retaining lower K values as simplified summaries of broader structure following best practices [20,21]. NGSadmix Q matrices and ancestry profiles were visualized globally, by region, by host, and by *Varroa* mitochondrial lineage using R.

To add a spatial perspective to the ancestry analyses, we used TESS3r to interpolate NGSadmix ancestry coefficients across geography. Site-level ancestry profiles were calculated by averaging individual Q values within each sampling site, separately by host and recorded early and recent sampling groups. Spatial ancestry surfaces were generated using a kriging interpolation model. We generated global maps for *V. destructor* collected from *A. mellifera* and regional maps for the Asian source range, including *V. destructor* collected from *A. cerana*.

To compare nuclear ancestry among sites carrying the same mitotype, a library was assigned to a nuclear cluster when its largest Q coefficient at $K = 12$ was $\geq 0.80$. Two sites were linked when each contained at least one library of the focal mitotype assigned to the same cluster. Links indicate shared ancestry and are displayed without directional arrows. All sampled sites carrying the focal mitotype were displayed, including those without qualifying links. Within each country and host, ancestry coefficients ($K = 12$) were averaged within site and period, and sites were weighted equally. Change between periods was measured as the total variation distance, half the sum over clusters of the absolute difference between recent and early mean Q. We obtained 95% percentile confidence intervals from 1,000 bootstrap resamples of sites within each period when both periods contained at least two sites. Unadjusted *P* values were calculated from 1,000 permutations of period labels among site-period profiles when both periods contained at least three sites.

#### Local ancestry along chromosomes

To characterize the genomic distribution of ancestry beyond genome-wide admixture proportions, we inferred local ancestry using PyLAE[22] across the seven largest scaffolds of *V. destructor*. The analysis included all 1,585 libraries used for genome-wide ancestry inference and the NGSadmix ancestry matrix ($K = 12$). Because several ancestry components lacked unadmixed representative individuals, we constructed ancestry-specific pseudo-reference allele frequencies directly from the genome-wide ancestry coefficients. For each biallelic SNP, the normalized diploid allele dosage was modeled as a linear combination of ancestry-specific allele frequencies, weighted by individual NGSadmix ancestry proportions, and estimated ancestry-specific allele frequencies by constrained least squares. We kept biallelic SNPs with a MAF $> 0.005$ and a missing genotype fraction $< 0.05$ (30,205 SNPs). Ancestry-informative markers (AIM) were selected to ensure that the difference between the maximum and minimum estimated allele frequencies across the 12 ancestry components was above 0.1, resulting in 18,652 AIMs. Local ancestry was inferred using windows of 50 SNPs and a Viterbi smoothing parameter $\alpha = 10{,}000$, corresponding to the median physical span of 0.97 Mb. Individual genome-wide NGSadmix ancestry proportions were used as ancestry priors. Local ancestry assignments were represented as a single unphased ancestry track per chromosome.

We assessed the robustness of J-associated ancestry inference in the United States using three approaches: (i) allele frequencies estimated from the complete dataset with individual ancestry priors, (ii) allele frequencies estimated after excluding United States samples, and (iii) allele frequencies estimated after excluding United States samples with uniform ancestry priors. For population-level comparisons, we combined individual local ancestry estimates in each genomic window. Recurrent J-associated ancestry regions were identified from concordant assignments.

#### Test of admixture and diagnostic alleles

To measure J ancestry in K-mitotype mites without relying on a clustering model, we selected 11,625 SNPs that are nearly fixed between J mites and European K mites (allele frequency of at least 0.90 in J mites from the United States and Brazil, and of at most 0.05 in K mites from Europe). For one adult female per collection (n = 1,284), J ancestry was the proportion of J alleles at these sites. The highest value among European K mites (2.6%) was taken as the level expected without J ancestry. J tracts were defined as runs of markers homozygous for the J allele that spanned at least 100 kb.

To test whether J alleles in K mites reflect admixture, we used the D statistic (ABBA-BABA test) [23], with *V. jacobsoni* as the outgroup and unadmixed J mites as the reference. Allele counts were extracted with bcftools 1.21, and D was computed with a custom script, with standard errors from a weighted block jackknife over 5-Mb blocks. A positive D means that the K group tested shares more alleles with J mites than the K group it is compared with. We compared recent K-mitotype mites from North America, and K mites from Japan with K mites from Europe, using one adult female per collection.

#### Population genetics analysis

We estimated Weir and Cockerham's FST from the 1,585 library dataset, using one adult female per collection, with 95% confidence intervals from a block jackknife. Pairwise $F_{ST}$ was computed among mites collected on *A. mellifera*, grouped by country and period, for groups of at least six mites. Temporal contrasts compared early and recent K-mitotype mites within a country, and *P* values came from 1,000 permutations of mites between periods. To locate differentiation along the genome, $F_{ST}$ was computed in non-overlapping 50-kb windows, and the 99th percentile of permuted values served as the threshold.

Heterozygosity was estimated for each single adult female (n = 1,506) from genotype likelihoods in ANGSD 0.940, because genotype calls at a depth of about 5× miss many heterozygous sites. For each mite, a folded site frequency spectrum was fitted with realSFS on the same positions of the seven chromosomes, and heterozygosity was the expected proportion of heterozygous sites. Groups were compared by the ratio of their medians, with 95% confidence intervals from 2,000 bootstrap replicates of collections, and by a linear model that included sequencing depth.

##### Acaricide resistance mutations

To relate J ancestry to known resistance mutations, we genotyped three codons in the 1,506 single adult females. Codon 925 of the voltage-gated sodium channel (NW_019211458.1, position 14,784,481) carries the substitutions L925V, L925I and L925M associated with resistance to pyrethroids. Codons 87 and 215 of the octopamine receptor Octβ2R (positions 21,414,903 and 21,415,286) carry N87S and Y215H, associated with resistance to amitraz. Genotypes were read from the joint callset before SNP filtering and retained when every base of the codon was read at least three times. A mite was counted as a carrier when it had at least one copy of the allele, and its codon was scored as lying in a J tract when a tract of that mite overlapped it.

#### Supplementary Text

##### Choice of K = 12 for nuclear ancestry with NGSadmix

NGSadmix was run ten times at each K from 1 to 30. The log-likelihood kept increasing over the whole range without a plateau, so no single K was statistically optimal (Fig. S7A). From $K = 5$, the ten runs often reached different maxima, and we retained the run with the highest likelihood at each K. We therefore treated K as a descriptive resolution and not as an estimate of the number of populations. The North American cluster separated from the founder ancestry shared with South Africa from $K = 9$. At $K = 12$, Iberia-North Africa also separated from Asia-Middle East, and South Asia from Iran. This partition was largely retained at neighboring values, with 92% and 94% of libraries keeping the same main cluster at $K = 11$ and $K = 13$ (Fig. S7B). Higher values subdivided these clusters by country and apiary (Fig. S9).

##### Local ancestry and genome-wide ancestry

To investigate how genome-wide ancestry components were distributed along individual chromosomes, we inferred local ancestry across all 1,585 libraries using ancestry-specific allele frequencies estimated from the $K = 12$ NGSadmix model. The dominant genome-wide and local ancestry components agreed in 96.7% of libraries (1,532 of 1,585). Discordant assignments were restricted to libraries with mixed genome-wide ancestry profiles (maximum $Q < 0.64$). Although this concordance was expected given the shared ancestry basis, local ancestry additionally resolved the physical arrangement of ancestry components along chromosomes, allowing us to identify recurrent genomic segments that were not apparent from genome-wide ancestry proportions alone.

Genome-wide ancestry proportions and chromosomal ancestry mosaics recovered broadly concordant population structure. Hierarchical clustering of genome-wide ancestry profiles identified 16 groups, whereas clustering of the local ancestry profiles identified 13 major genomic patterns (adjusted Rand index = 0.850; normalized mutual information = 0.888) (Fig. S15).

The J-associated, European, Russian, Japanese K1, and native-host ancestry groups were highly concordant between the two representations. In contrast, groups with mixed genome-wide ancestry frequently merged or separated when the chromosomal distribution of ancestry was considered. For example, a global ancestry group comprising 106 libraries with predominantly mixed C2 and C6 ancestry separated into four local ancestry groups containing 56, 20, 20, and

10 libraries. These differences indicate that genome-wide ancestry proportions do not fully capture the structure of admixed genomes (Figs. S15 and S16).

##### J-associated local ancestry in North American mites

Local ancestry inference provided a complementary view of the persistence of J-associated nuclear ancestry. Among the 47 libraries assigned to the J1 mitochondrial lineage, the mean genome-wide proportion of the corresponding nuclear ancestry component (C7) was 97.9%. Historical J1 mites from the United States ($n = 12$) had a mean local C7 proportion of 92.8%, whereas historical K1 mites ($n = 36$) had only 0.29%. In recent US K1 mites ($n = 121$), the mean local C7 proportion increased to 1.54%.

This signal persisted across changes in the ancestry-informative marker panel, exclusion of US samples from pseudo-reference allele-frequency estimation, and removal of individual ancestry priors. Across three inference configurations, 55 recent K1 mites consistently carried at least 1% C7-associated local ancestry, 32 carried at least 2%, and five carried at least 5% (Fig. S13).

Because the predominant North American ancestry component (C1) itself represents a historically admixed genetic background, assignment to C1 does not exclude the presence of J-derived alleles. The fraction assigned directly to C7 therefore captures a different aspect of introgression from the proportion of J-associated diagnostic alleles.

J-associated local ancestry was not distributed uniformly along the genomes of recent US K1 mites. Several genomic regions repeatedly showed C7 assignments across the three inference configurations. The strongest recurrent signal occurred on chromosome 2 (NW_019211455.1), between approximately 56 and 61 Mb. Nineteen recent K1 mites carried at least one consensus 1-Mb window within this region, 15 carried at least two, and five carried at least three. The strongest window had a minimum support of 16 mites and 13 sampling sites across the three inference configurations. Additional recurrent C7-associated regions were detected on chromosomes 1, 2, 4, and 7. The recurrence of these signals across sampling sites indicates that J-associated local ancestry was not restricted to a few individual genomes (Fig. S14).

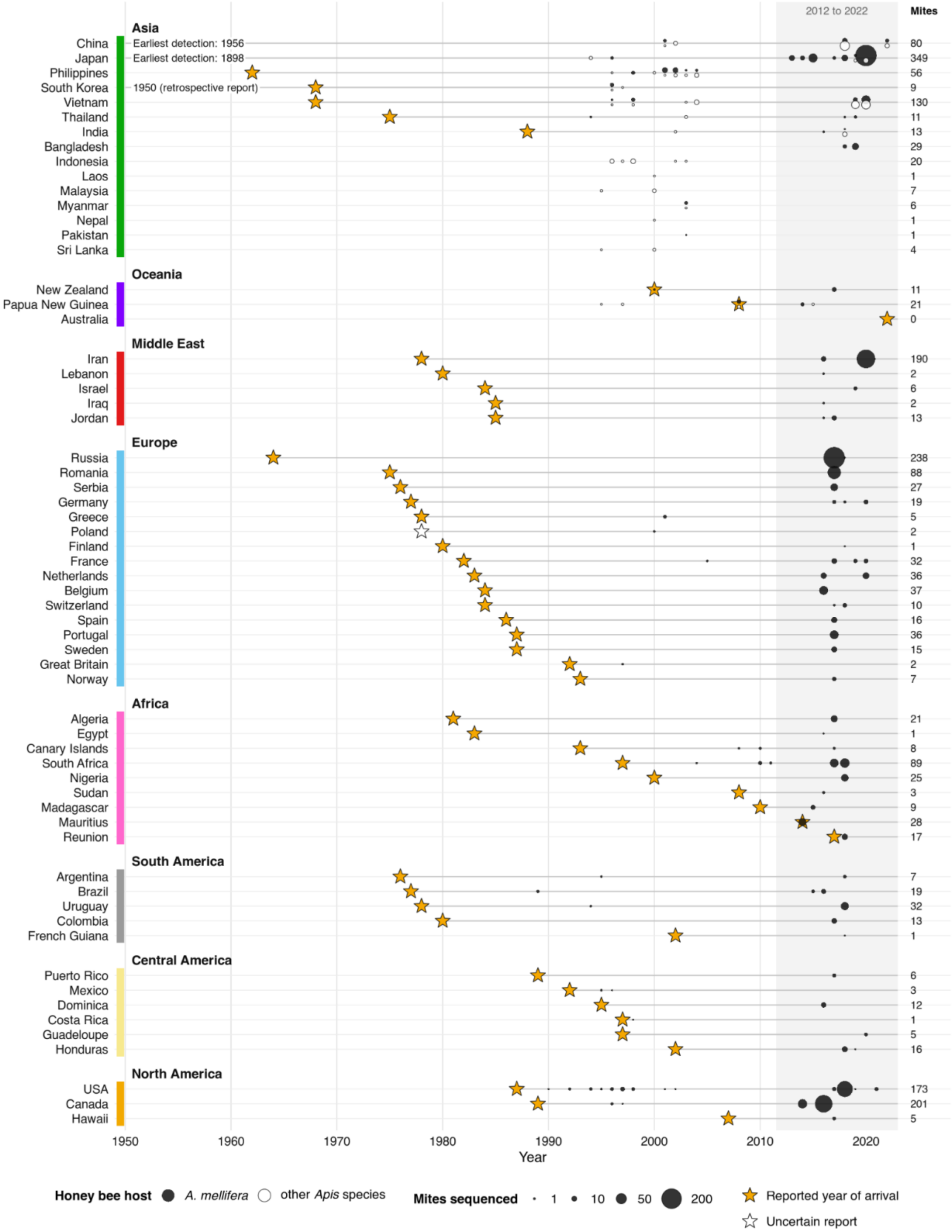



**Fig. S1.**
**Summary of *Varroa spp.* arrival report and sampling temporal distribution per country.**
Despite some areas of uncertainty, particularly in regions dominated by traditional beekeeping,

the mite continues to expand into isolated regions and remote islands, with the most recent documented invasions in Reunion Island (2017) and Australia (2022). Our sampling design covers most invasive and native regions and samples across different timelines with a focused effort between 2016 and 2021. In addition, specimens span the early stages of invasion in *A. mellifera* (heatmap from blue to purple), from the first reports (stars) to late-stage invasions, and include mites collected from other *Apis* hosts for comparison (heatmap from grey to black).

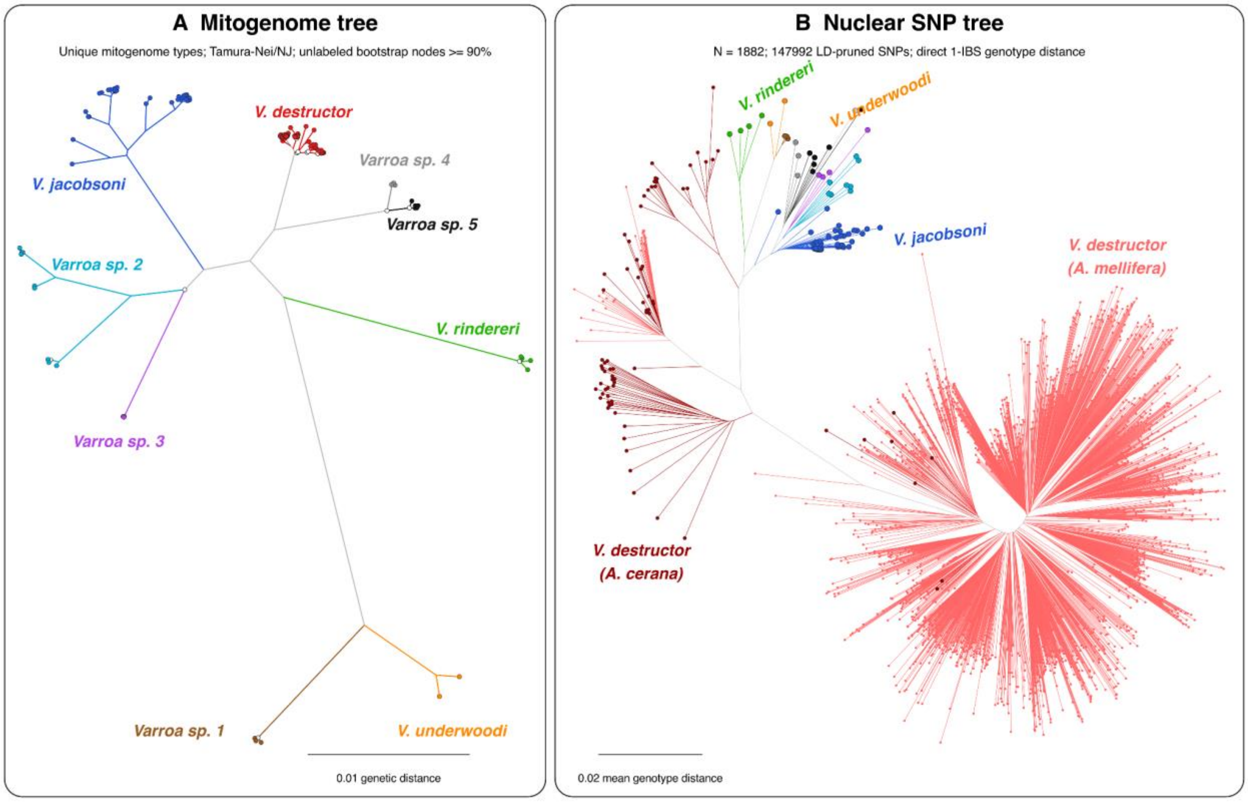


**Fig. S2.**

**Mitochondrial and nuclear comparisons across the genus Varroa identify V. destructor as the only lineage driving the global *A. mellifera* pandemic.** To place the invasive mite in a genus-wide context, we compared *V. destructor* with all sampled *Varroa* species and putative species using both mitochondrial genomes and genome-wide nuclear SNPs. The invasive mites collected from *A. mellifera* fall within *V. destructor*, showing that the global pandemic derives only from *V. destructor* maternal lineages rather than from multiple mite species. (A) Neighbor-joining tree of 133 unique mitotypes (after strict filtering) based on Tamura-Nei distances showing nodes with bootstrap support $\geq 90\%$. Mitochondrial variation separates the sampled *Varroa* taxa into distinct maternal lineages, including *V. destructor, V. jacobsoni, V. underwoodi, V. rindereri, and* undetermined *Varroa spp. 1-5.* (B) Nuclear SNP tree based on 1,882 mites and 147,992 LD-pruned SNPs using direct 1-IBS genotype distances. Most of the *V. destructor* sampled from the original host *A. cerana* remains genetically distinguishable from the pandemic *A. mellifera*-associated expansion.

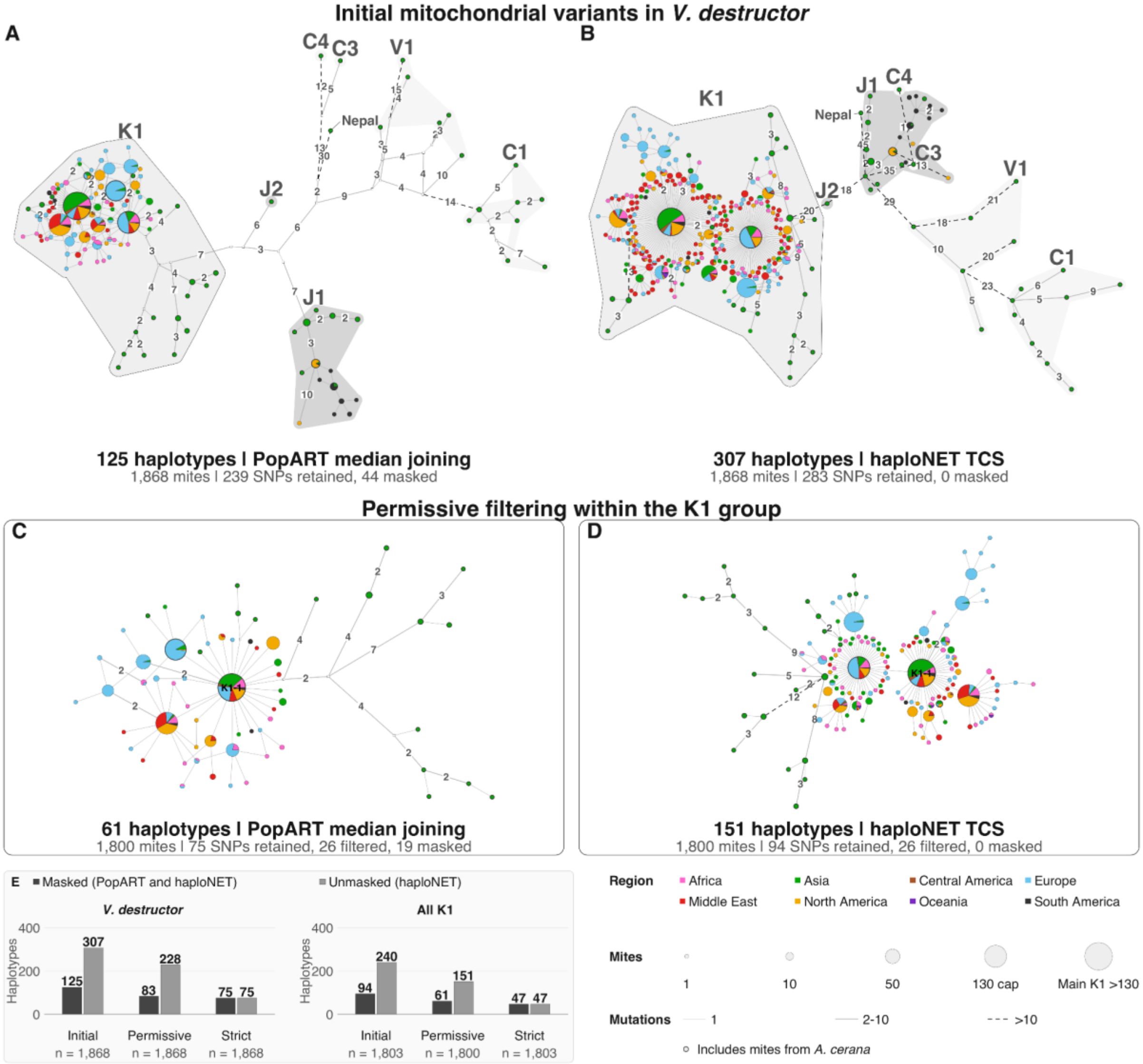


**Fig. S3.**

**Higher mitogenomic diversity of *V. destructor* detected at more permissive filtering strategies.** Common haplotypes shared across regions are surrounded by rarer variants, but the diversity recovered depends on filtering and missing-data inclusivity. Comparative networks show how the initial mitogenomic variants across *V. destructor* (A-B) behave after a second filtering layer within the K1 group (C-D), using PopART median joining (A, C) and haploNET TCS networks (B, D). Haplotype counts change with filtering and masking (E), converging under strict filtering to 75 haplotypes across *V. destructor* and 47 within K1. Pie colors indicate sampling regions, and pie sizes reflect sample counts. Thick outlines identify haplotypes found in mites from *A. cerana*, either exclusively or shared with *A. mellifera*. Connecting lines indicate mutational steps; numbers show two or more mutations, and hollow squares represent inferred unsampled nodes.

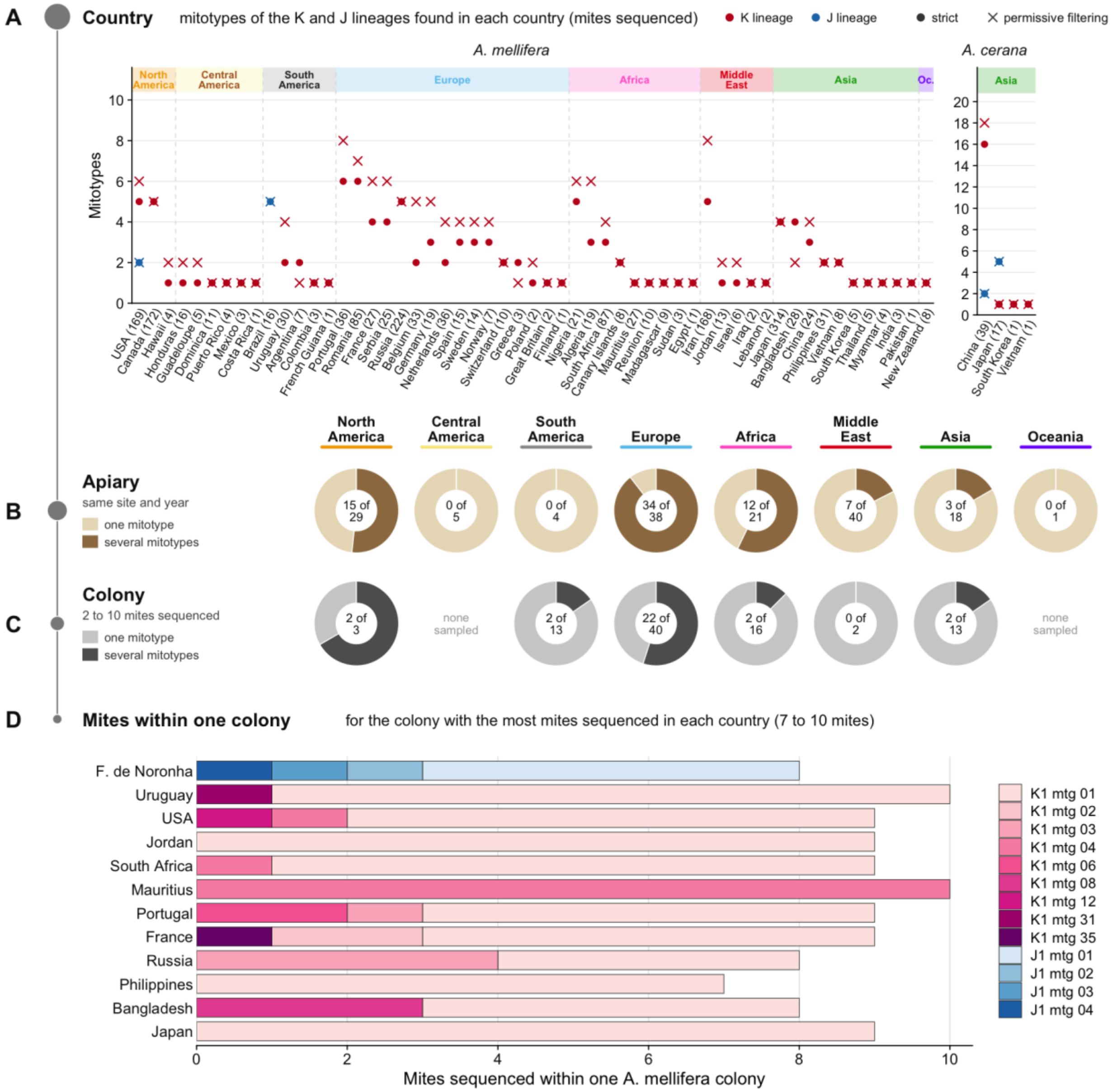



**Fig. S4.**
**Distinct *V. destructor* mite maternal lineages can co-infest *A. mellifera* colonies across the invasive range.** Across countries and continents, we sequenced 2 to 10 mites per colony to assess intracolonial diversity. The coexistence of multiple maternal lineages per country (A), within the same apiary across regions (B) and within honey bee colonies (C) supports invasion dynamics involving multiple founding lineages and dispersal pathways. Intra-colonial diversity varies across countries, with up to four mitotypes coexisting (D), giving opportunities for admixture in closed and multi-infested brood cells.

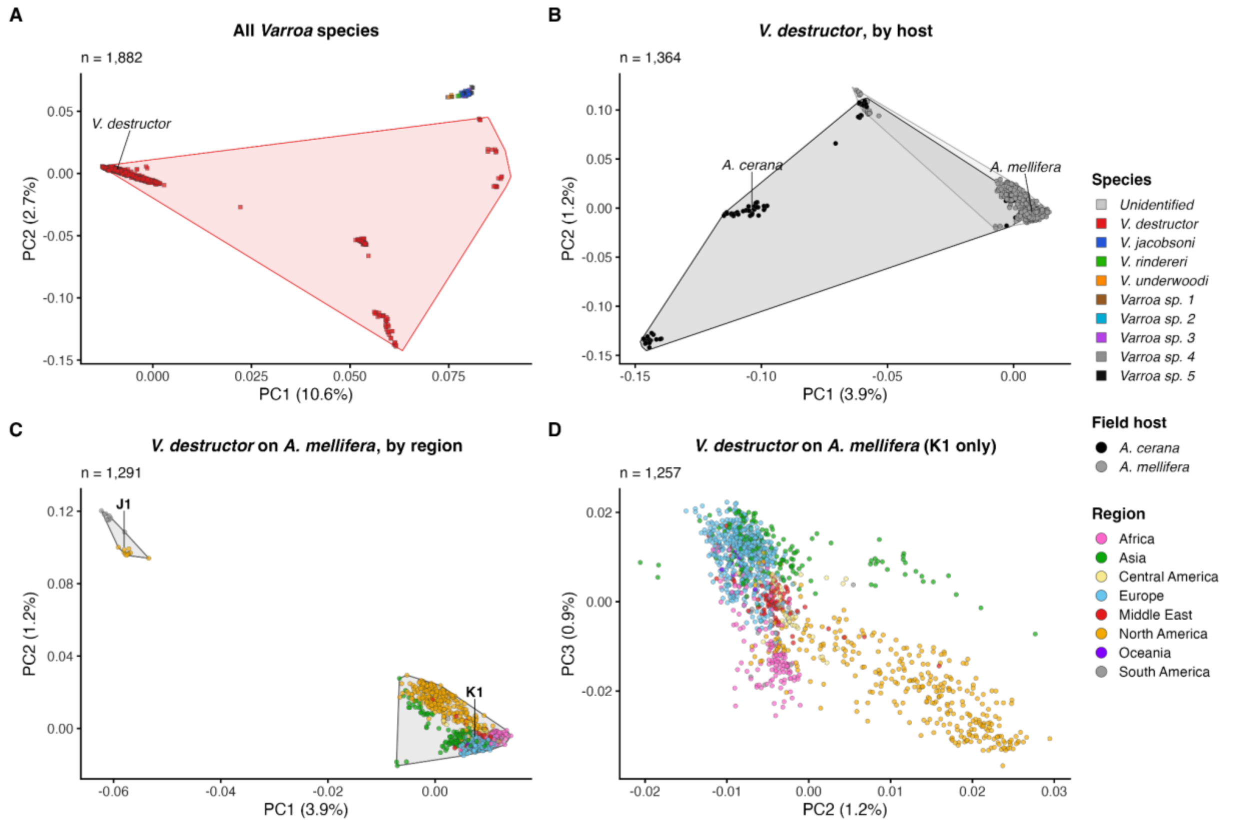


**Fig. S5.**
**Principal component analysis of LD-pruned nuclear SNPs showing genetic structure across the global *Varroa spp.* dataset.** (A) Genus-wide PCA including all filtered *Varroa* genomes with curated species assignments (n = 1,882). (B) PCA of *V. destructor* genomes colored by recorded host association (n = 1,364). (C) *A. mellifera*-associated *V. destructor* samples colored by geographic region. (D) PC2 versus PC3 for the same *A. mellifera*-associated V. destructor subset after removing J mitotype samples, highlighting regional structure not fully resolved on PC1. Shapes indicate sampling period where shown.

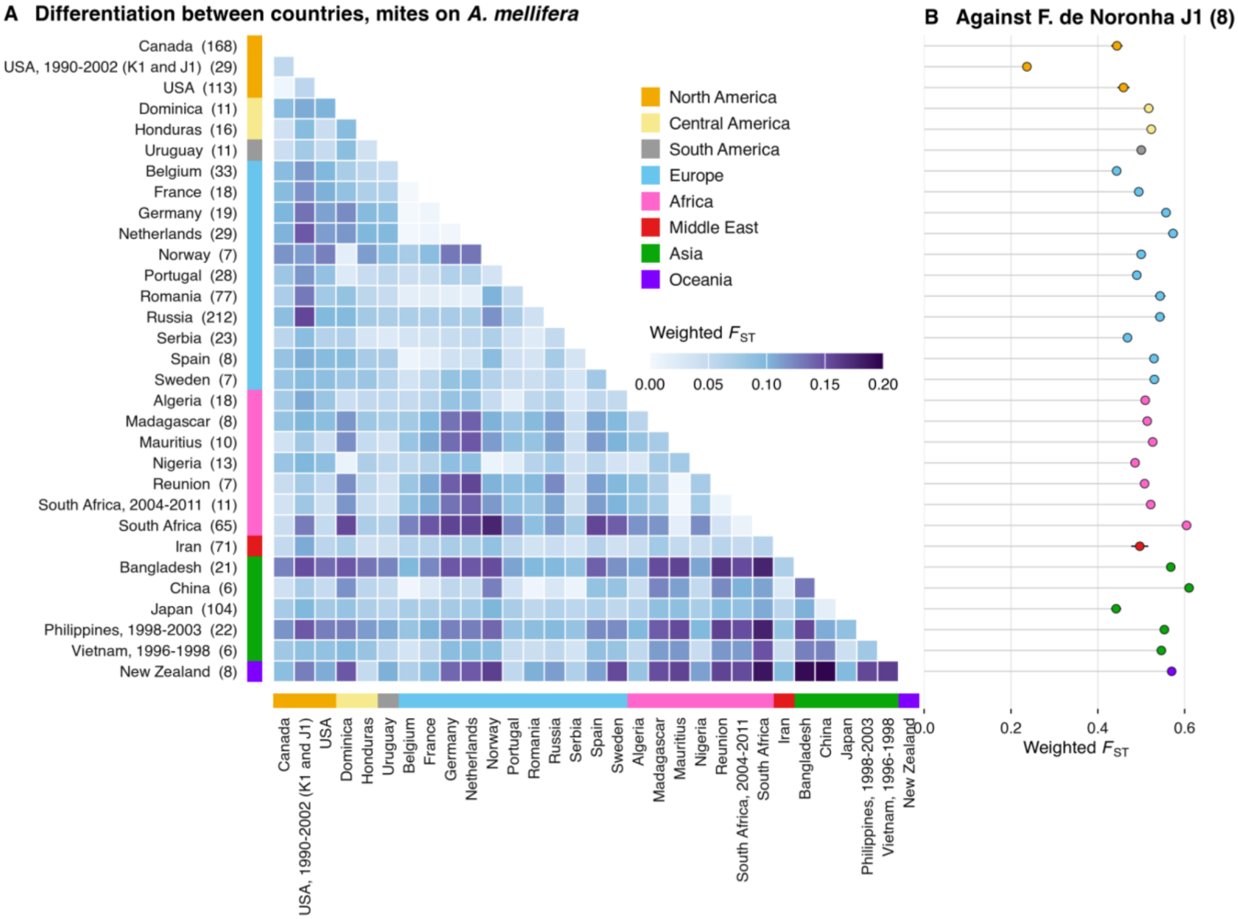


**Fig. S6.**

**Between-country genetic differentiation among invasion-period K groups.** (A) Pairwise weighted $F_{ST}$ among *V. destructor* groups defined by host, country, and invasion period (n > 5). Rows and columns represent country-by-period comparisons, with EI indicating early invasion samples and LI indicating late invasion samples. Side color bars indicate geographic region. Darker purple cells indicate higher genetic differentiation, while lighter blue cells indicate lower differentiation. (B) Same country comparisons against the divergent Japanese ancestry population of Fernando de Norohna, isolated since 1984.

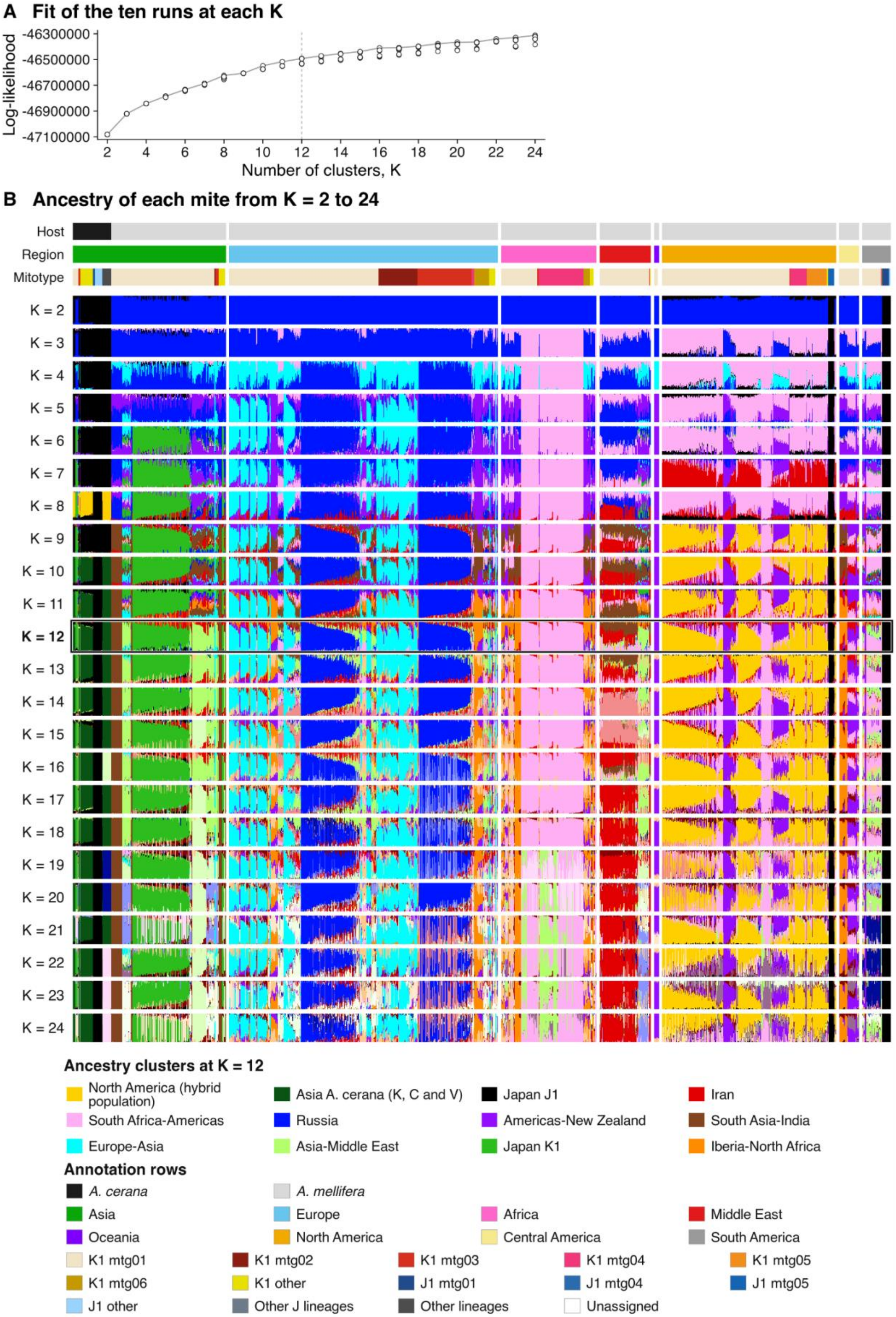

A Fit of the ten runs at each K
Log-likelihood
-46300000
-46500000
-46700000
-46900000
-47100000
2 4 6 8 10 12 14 16 18 20 22 24
Number of clusters, K
B Ancestry of each mite from K = 2 to 24
Host
Region
Mitotype
K = 2
K = 3
K = 4
K = 5
K = 6
K = 7
K = 8
K = 9
K = 10
K = 11
K = 12
K = 13
K = 14
K = 15
K = 16
K = 17
K = 18
K = 19
K = 20
K = 21
K = 22
K = 23
K = 24
Ancestry clusters at K = 12
North America (hybrid population)
Asia A. cerana (K, C and V)
Japan J1
Iran
South Africa-Americas
Russia
Americas-New Zealand
South Asia-India
Europe-Asia
Asia-Middle East
Japan K1
Iberia-North Africa
Annotation rows
A. cerana
A. mellifera
Asia
Europe
Africa
Middle East
Oceania
North America
Central America
South America
K1 mtg01
K1 mtg02
K1 mtg03
K1 mtg04
K1 mtg05
K1 mtg06
K1 other
J1 mtg01
J1 mtg04
J1 mtg05
J1 other
Other J lineages
Other lineages
Unassigned

**Fig. S7.**

**NGSadmix runs from K = 2 to 24 show admixture and geographical genetic structure within maternal lineages in *Varroa destructor* mites.** (A) Log-likelihood of the ten NGSadmix runs at each K. The dashed line marks K = 12, the resolution used in the main text. (B) Ancestry of the 1,585 libraries at each K, with the K = 12 row framed. Libraries keep the same position in every row, under three lines giving the host, the region and the main mitotypes. Each cluster keeps its color across K, so the rows show how structure within maternal lineages appears as K increases.

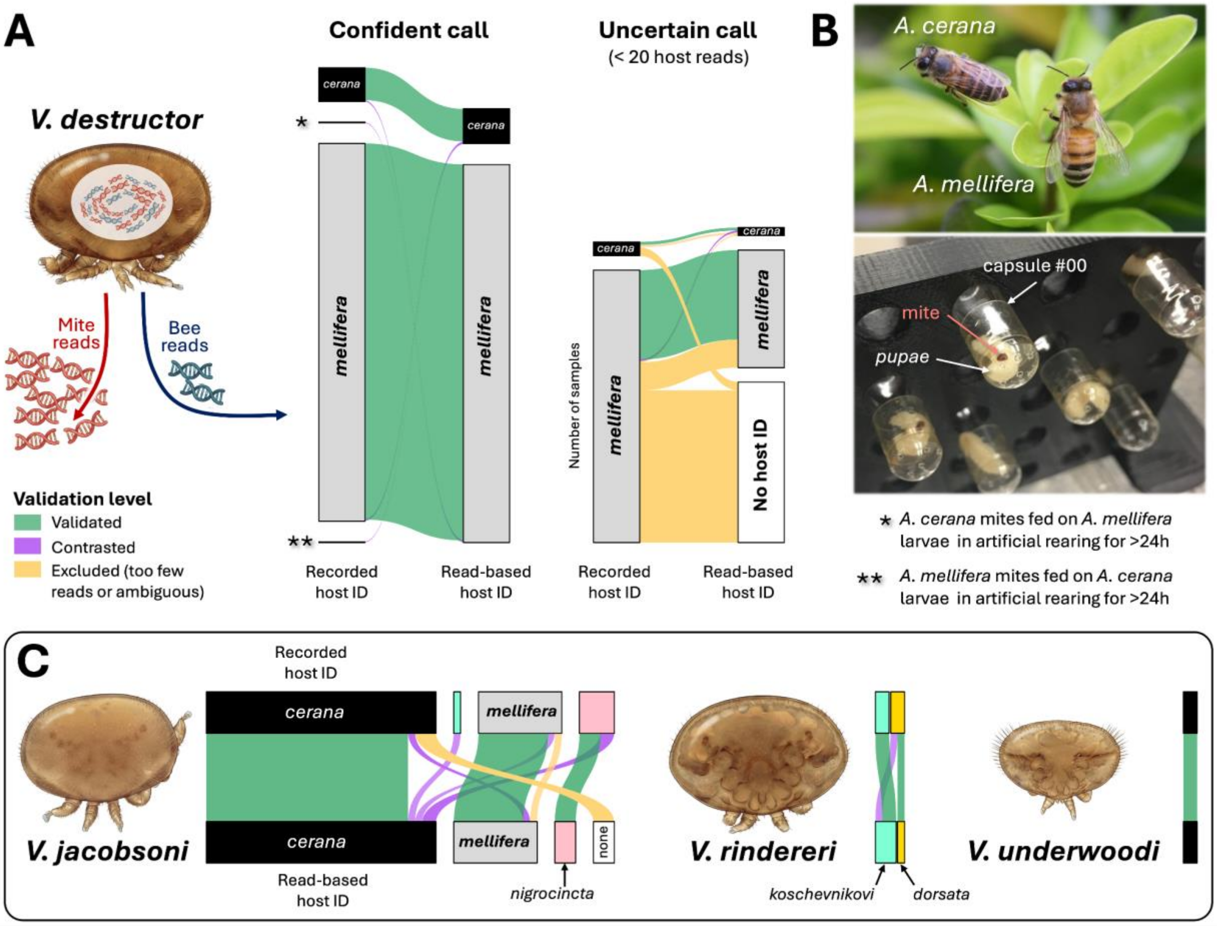


**Fig. S8.**

***Varroa spp.* metagenomics allows reliable inference of the most recently fed host species and evidence of gene flow.** (A) Alluvial plots showing recorded host identity (field collection) versus read-based host identity inferred from honey bee mitochondrial reads detected within mites. In *V. destructor*, most confident calls (>20 host reads) are validated (green), indicating concordance between recorded and read-based host identities, whereas a minority are not (purple). Uncertain calls are mostly excluded (yellow) due to insufficient or ambiguous host signals. (B) Asterisks denote experimental feeding assays in which female adult mites were translocated between *A. cerana* and *A. mellifera* (illustrated in photographs) and allowed to feed on pupae in artificial rearing capsules (set-up picture). The host signal demonstrates that mites retain detectable host DNA from the most recent feeding event. (C) Parallel plots for other *Varroa* species show greater heterogeneity in read-based host identification, particularly for hosts beyond *A. cerana* and *A. mellifera*.

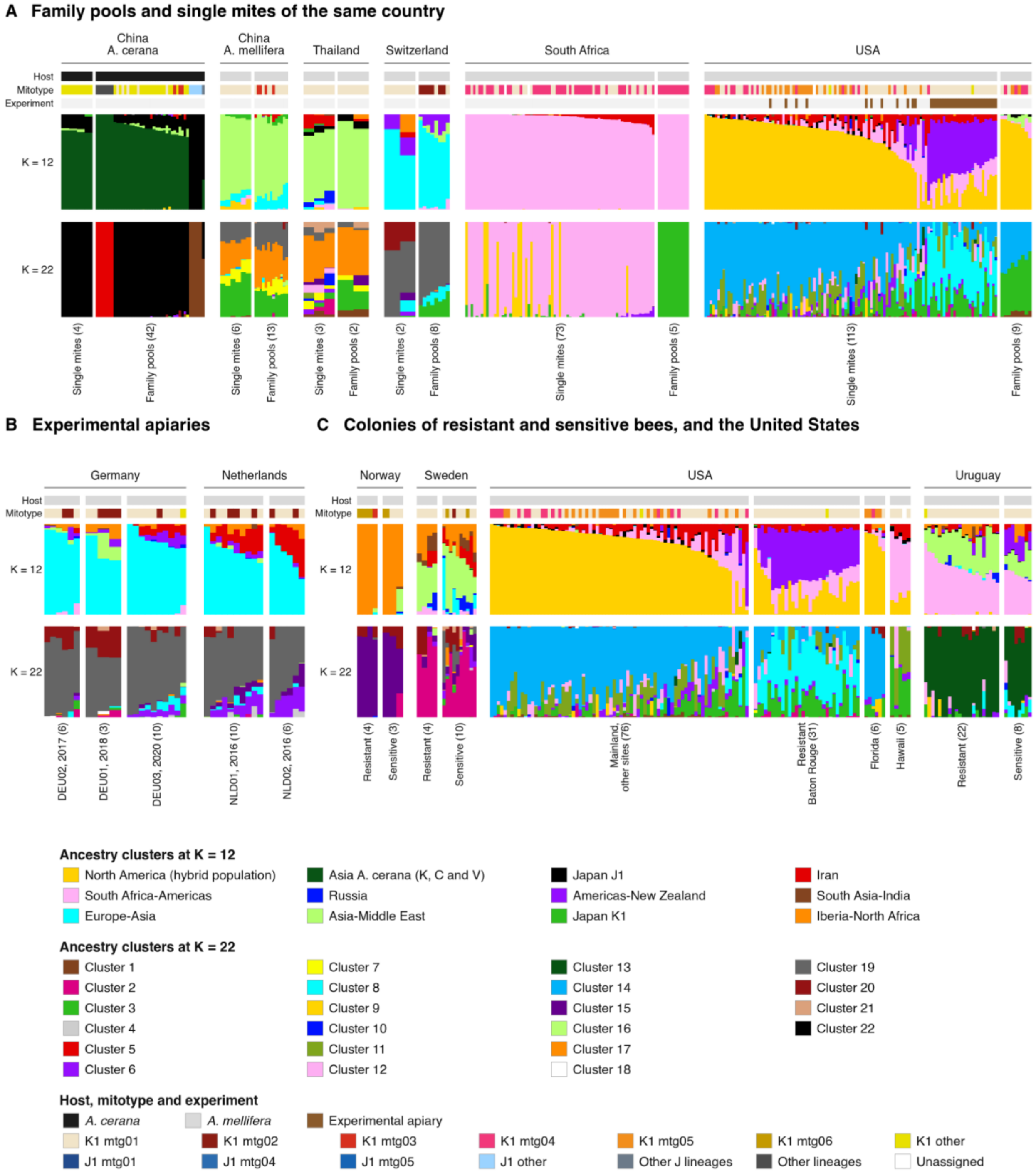


**Fig. S9.**

**Nuclear ancestry reveals temporal, library type, and apiary-level structure in the global *V. destructor* dataset.** Each panel shows NGSadmix ancestry at K = 12 and, below it, at K = 22, with host and mitotype above. (A) Family pools next to single mites of the same country, showing that pools recover the ancestry of single mites. (B) Experimental apiaries from the same country, differing from one another at K = 22. (C) Colonies of resistant and sensitive bees in the

United States, where the mainland sites ($n = 76$) are next to the Baton Rouge breeding station ($n = 31$), a Florida apiary ($n = 6$), and Hawaii ($n = 5$).

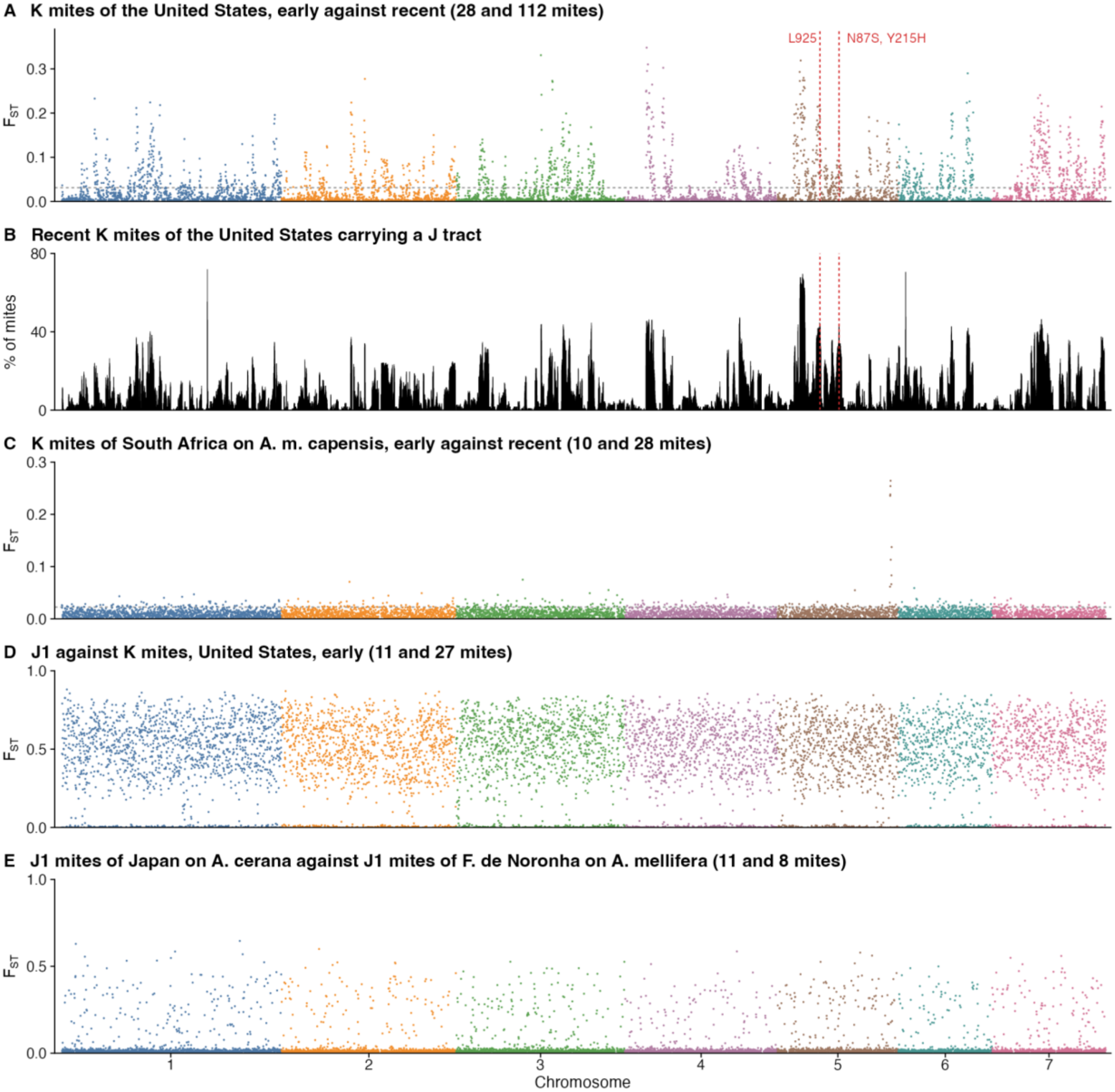



**Fig. S10.**

**Differentiation along the genome of K mitotypes mites and when compared to the J isolated populations and native ones.** $F_{ST}$ in 50-kb windows along the seven chromosomes. (A) Early against recent K mites from the United States (n = 28 and 112), with red lines at the two resistance loci. (B) Share of recent mites from the United States carrying a J tract, which increased with $F_{ST}$ in A. (C) Early against recent K mites from South Africa (n = 10 and 28), where differentiation stays low along the whole genome. (D) J against K mites from the early United States (n = 11 and 27), differentiated across the genome. (E) J mites from A. cerana in Japan against J mites from Fernando de Noronha (n = 11 and 8).

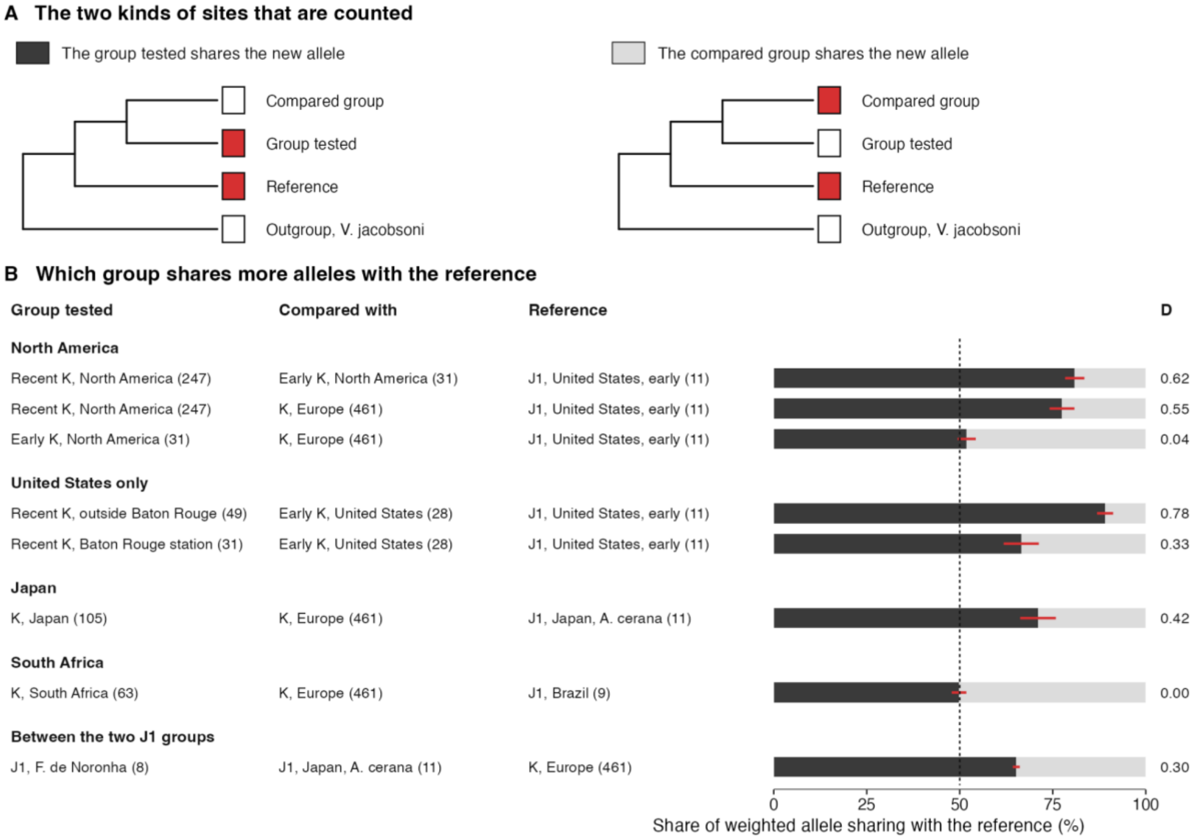


| Group tested | Compared with | Reference | D |
| --- | --- | --- | --- |
| **North America** | | | |
| Recent K, North America (247) | Early K, North America (31) | J1, United States, early (11) | 0.62 |
| Recent K, North America (247) | K, Europe (461) | J1, United States, early (11) | 0.55 |
| Early K, North America (31) | K, Europe (461) | J1, United States, early (11) | 0.04 |
| **United States only** | | | |
| Recent K, outside Baton Rouge (49) | Early K, United States (28) | J1, United States, early (11) | 0.78 |
| Recent K, Baton Rouge station (31) | Early K, United States (28) | J1, United States, early (11) | 0.33 |
| **Japan** | | | |
| K, Japan (105) | K, Europe (461) | J1, Japan, A. cerana (11) | 0.42 |
| **South Africa** | | | |
| K, South Africa (63) | K, Europe (461) | J1, Brazil (9) | 0.00 |
| **Between the two J1 groups** | | | |
| J1, F. de Noronha (8) | J1, Japan, A. cerana (11) | K, Europe (461) | 0.30 |

**Fig. S11.**
**K mites of North America and Japan share J alleles in excess.** (A) At an ABBA site the group tested shares the new allele with the J reference, at a BABA site the compared group does. (B) Share of ABBA sites in eight tests, with the group tested, the group compared and the reference of each, and D at right. The dashed line marks 50%, the share expected without excess sharing, and red segments give three standard errors. Recent K mites of North America and K mites of Japan lie far above 50%, unlike early K mites of North America and K mites of South Africa.

**PyLAE local ancestry along the genome of every mite from North America**

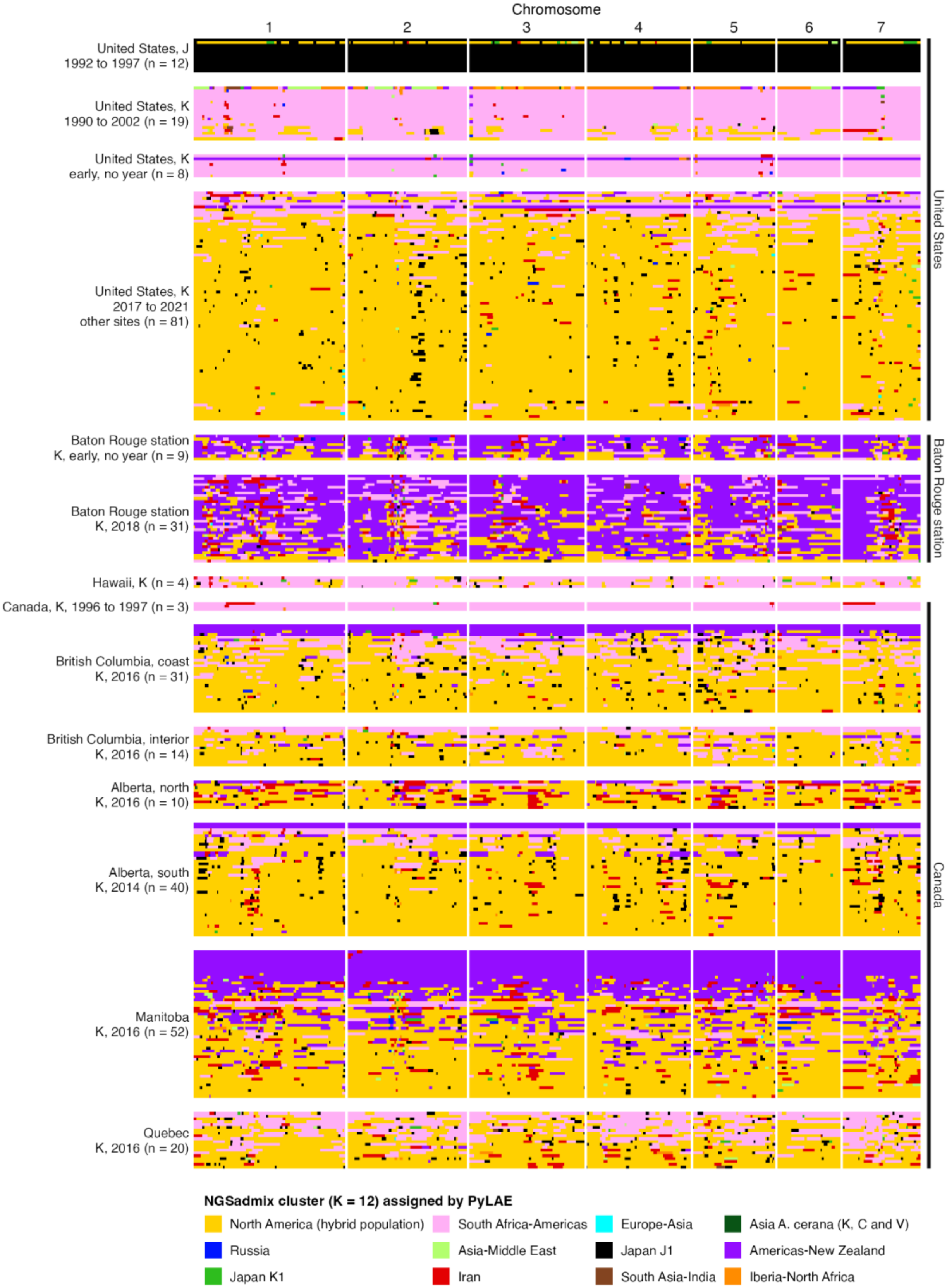

**Fig. S12.**
**Local ancestry of every mite from North America.** PyLAE computed ancestry along the seven chromosomes of 334 single mites from the United States, Hawaii and Canada, one mite per row. Mites are grouped by country, mitotype and period, from the early J and K mites of the United States at the top to the Canadian provinces at the bottom. Recent mites of the mainland carry the North American ancestry along most of their genome, whereas mites from the Baton Rouge breeding station and from Hawaii are mosaics.

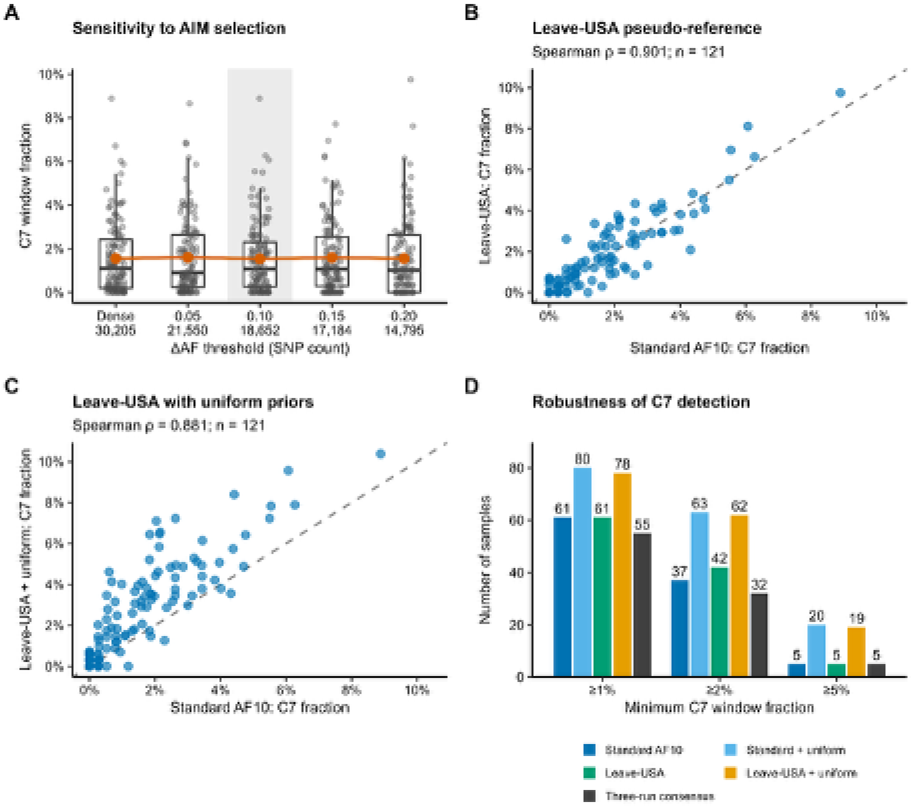



**Fig. S13.**

**Robustness of J-associated nuclear ancestry detection in contemporary US K1 mites.**

(A) Sensitivity of inferred C7 ancestry to ancestry-informative marker (AIM) selection. Five SNP panels were compared, ranging from the complete quality-filtered set of 30,205 SNPs to subsets selected using minimum allele-frequency differences ($\Delta$AF) of 0.05, 0.10, 0.15, and 0.20 across the 12 ancestry components. Points represent individual samples, boxes indicate the interquartile range, horizontal black lines indicate medians, and orange points connected by a line indicate means. The shaded background highlights the $\Delta$AF = 0.10 configuration selected for the main analysis.

(B) Comparison of C7 estimates obtained using the standard pseudo-reference allele frequencies and those re-estimated after excluding all US samples, while retaining individual-specific ancestry priors.

(C) Comparison of standard C7 estimates with those obtained after excluding US samples from pseudo-reference estimation and applying uniform ancestry priors. Dashed lines in panels B and C indicate equality between estimates. Spearman rank correlation coefficients are shown.

(D) Numbers of samples exceeding minimum C7 window fractions of 1%, 2%, and 5% under four analytical configurations. Three-run consensus denotes samples meeting the corresponding threshold under all three configurations used in the primary robustness analysis: standard AF10, leave-USA AF10, and leave-USA AF10 with uniform priors.

Local ancestry fractions are defined as the proportion of genomic windows assigned to C7 rather than the proportion of physical genome length. All analyses were performed on the same 121 contemporary US samples carrying the K1 mitochondrial lineage.

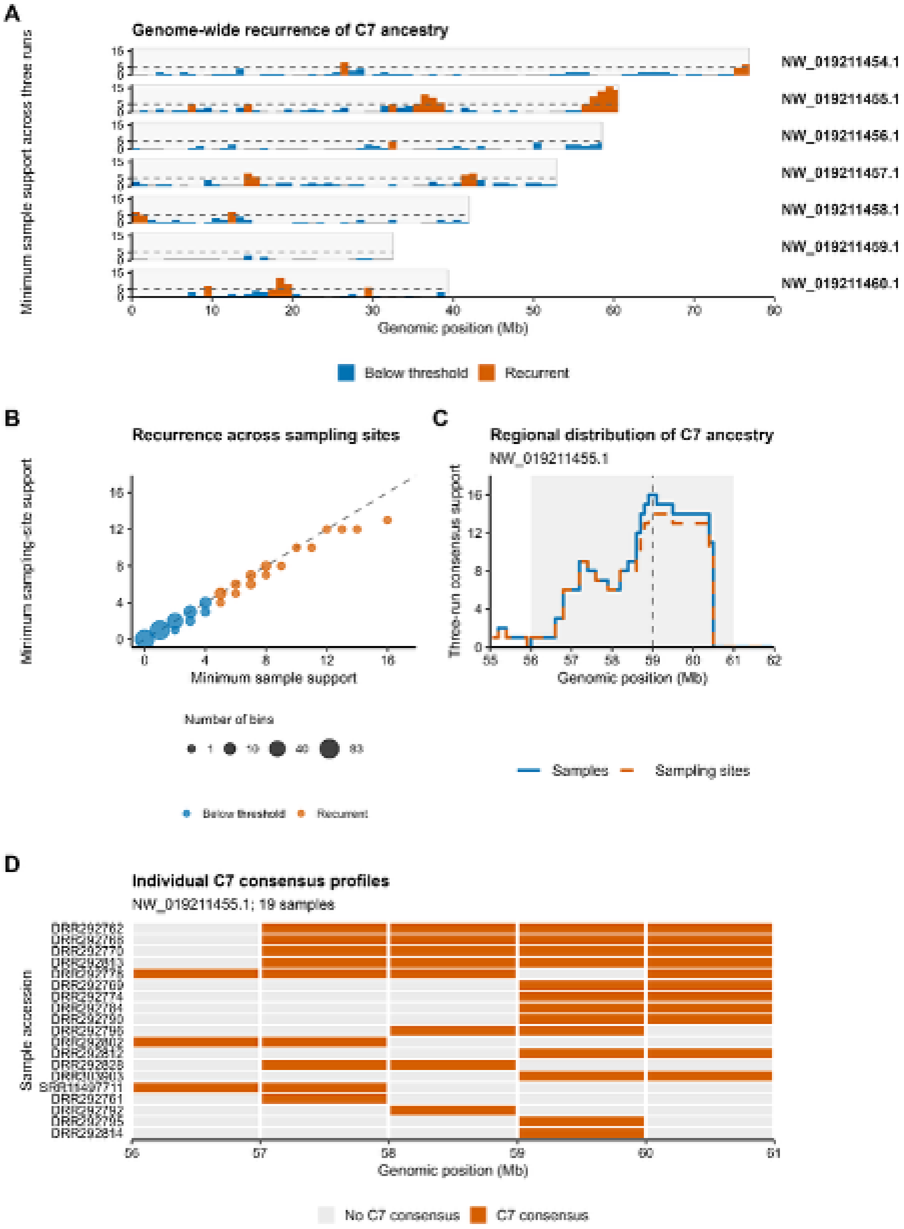


**Fig. S14.**

**Genomic distribution of recurrent J-associated ancestry in contemporary US K1 mites.**

(A) Distribution of C7 ancestry across the seven major genomic contigs in 121 contemporary US mites carrying the K1 mitochondrial lineage. For each 1 Mb bin, support is defined as the minimum number of samples with C7 ancestry across three analytical configurations: standard AF10, leave-USA AF10, and leave-USA AF10 with uniform ancestry priors. Orange bars identify 28 recurrent bins supported by at least five samples in each configuration, whereas blue bars indicate lower positive support. Gray bars along the baseline indicate bins not represented in the source summary table. The dashed horizontal line indicates the recurrence threshold of five samples.

(B) Relationship between minimum sample support and minimum sampling-site support across the three analytical configurations. Symbol size reflects the number of 1 Mb bins sharing the corresponding combination of support values. The dashed diagonal indicates equality between sample and sampling-site counts. Of the 28 recurrent bins, 27 were supported by samples from at least five sampling sites in each configuration.

(C) Regional distribution of C7 ancestry along NW_019211455.1 between 55 and 62 Mb. Solid blue and dashed orange lines indicate the numbers of samples and sampling sites, respectively, with three-run consensus C7 ancestry in 100 kb intervals. The shaded area highlights the recurrent region between 56 and 61 Mb. Maximum support was observed between 58.9 and 59.1 Mb, involving 16 samples from 14 sampling sites. The 100 kb binning provides a finer representation of inferred ancestry profiles but does not imply equivalent resolution of ancestry tract boundaries.

(D) Individual C7 consensus profiles across five consecutive 1 Mb bins spanning the 56–61 Mb region of NW_019211455.1. The 19 samples with at least one consensus-positive bin are ordered by the number of positive bins and the longest consecutive series of positive bins. Orange indicates agreement among all three analytical configurations on the presence of C7 ancestry within a bin; gray indicates absence of such consensus. Fifteen samples had at least two consensus-positive bins, and five had four positive bins, including four samples with four consecutive positive bins.

Minimum support across configurations in panels A and B does not necessarily imply agreement on sample identities, whereas panels C and D represent sample-level consensus.

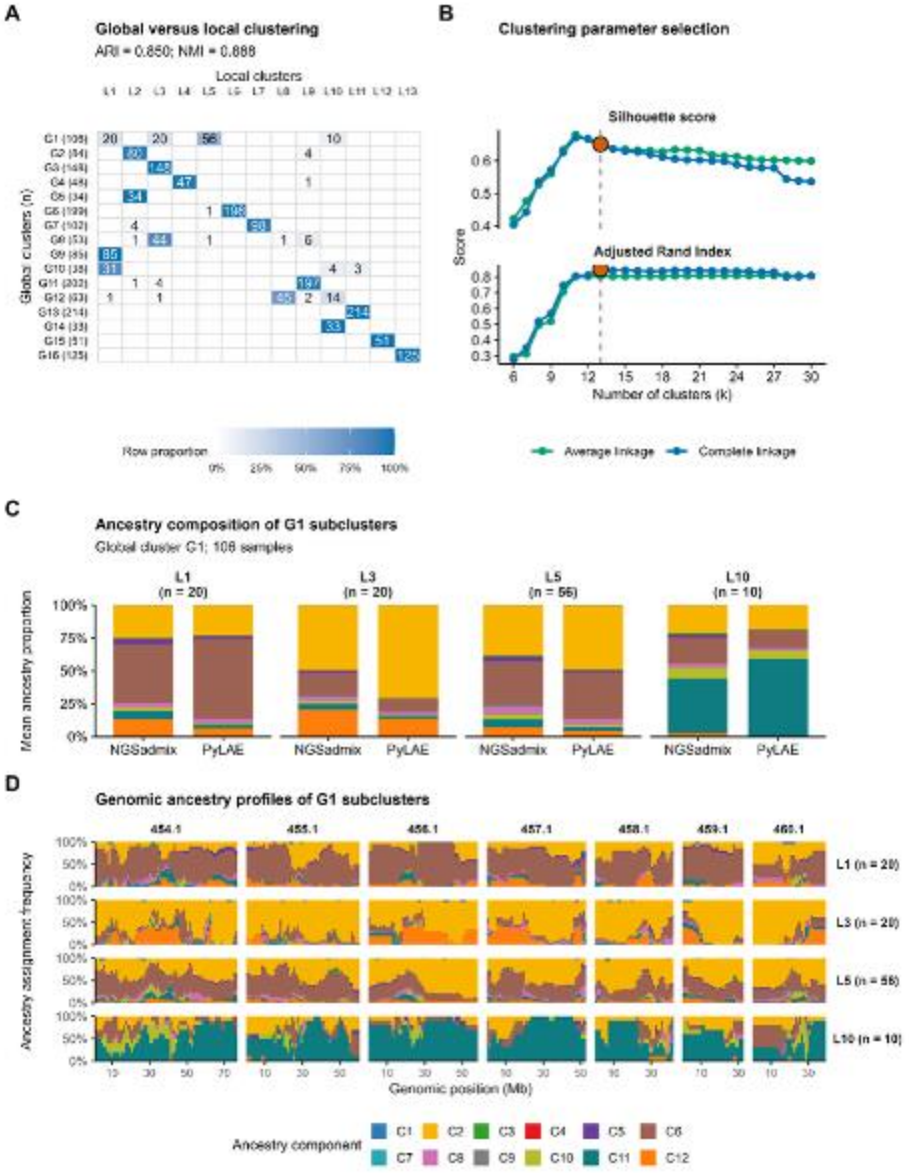


**Fig. S15.**

**Population structure inferred from global and local ancestry.**

(A) Correspondence between global ancestry-based clusters (G1–G16) and local ancestry-based clusters (L1–L13) for 1,585 Varroa destructor samples. Global clusters were obtained by hierarchical clustering of the 12 NGSadmix ancestry proportions using Euclidean distance and Ward.D2 linkage. Local clusters were obtained by hierarchical clustering of genomic ancestry assignments using Hamming distance and complete linkage. Cell colors indicate the proportion of each global cluster assigned to the corresponding local cluster, and numbers indicate absolute sample counts. Overall agreement between the two classifications was high (adjusted Rand index, ARI = 0.850; normalized mutual information, NMI = 0.888).

(B) Sensitivity of local ancestry-based clustering to linkage method and number of clusters. Average and complete linkage were evaluated for $k = 6–30$ using silhouette scores and agreement with the global ancestry-based classification. Orange symbols indicate the selected configuration (complete linkage, $k = 13$), which provided a balance between internal clustering quality and concordance with global population structure.

(C) Mean ancestry composition of the four local ancestry-based subclusters identified within global cluster G1 (106 samples). Paired stacked bars compare mean NGSadmix ancestry proportions with mean PyLAE window assignment fractions for each subcluster. The four groups differ particularly in the relative contributions of C2, C6, C11, and C12.

(D) Genomic ancestry profiles of the four G1 subclusters across the seven major contigs. For each 1 Mb interval, colored segments represent the proportion of samples assigned to each of the 12 ancestry components. Of the 365 genomic intervals, 364 contained ancestry assignments for all samples; the first interval of NW_019211454.1 lacked assignments and was excluded from the profiles. Contig widths are proportional to their represented physical spans. Ancestry component colors are consistent between panels C and D.

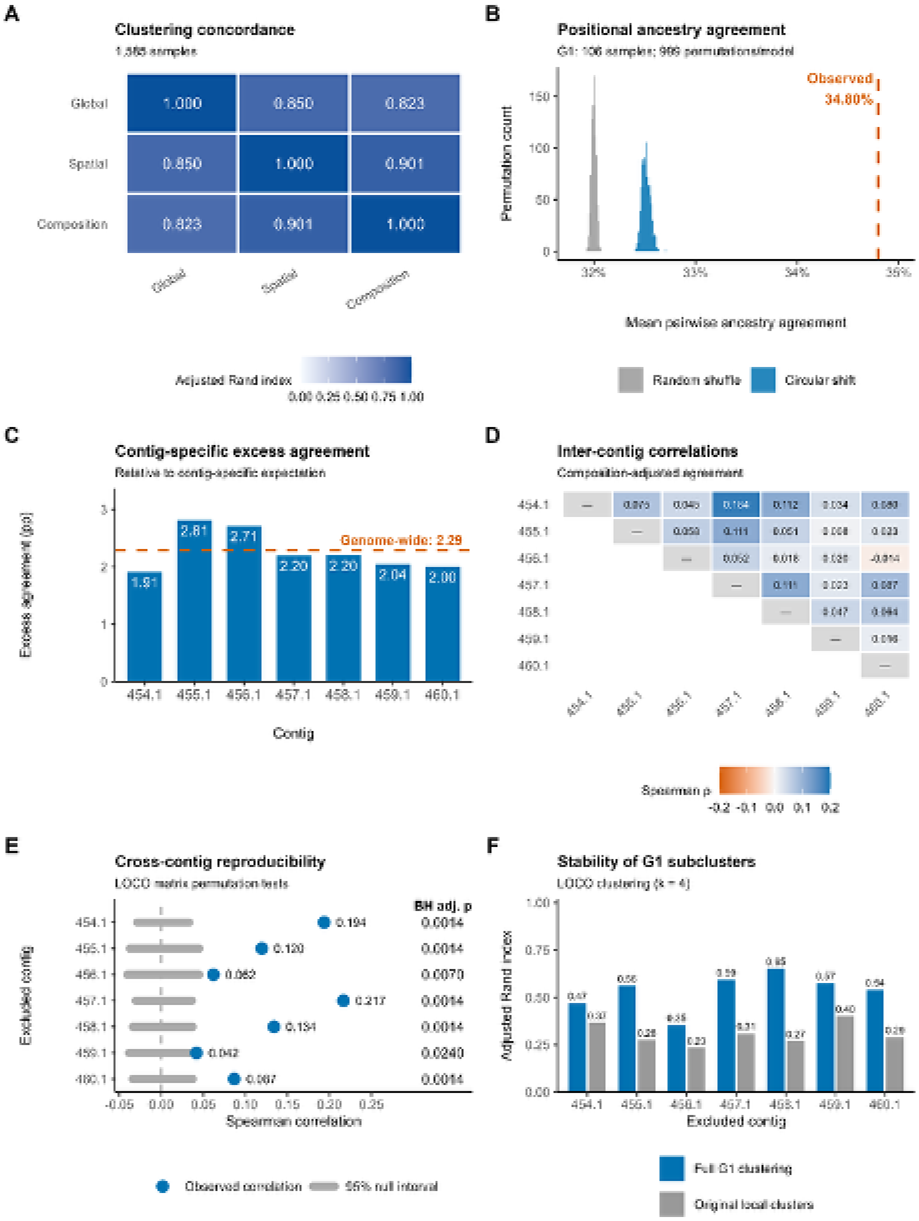


**Fig. S16.**

**Positional ancestry information beyond genome-wide ancestry composition.**

(A) Concordance between three ancestry-based clustering approaches across 1,585 Varroa destructor samples: global clustering based on NGSadmix ancestry proportions, spatial clustering based on Hamming distances between PyLAE genomic ancestry assignments, and composition-only clustering based on total variation distances between individual PyLAE ancestry proportions. Numbers indicate adjusted Rand indices (ARI).

(B) Observed mean pairwise ancestry agreement among 106 samples belonging to global cluster G1 compared with two permutation null distributions. Random shuffling of genomic ancestry assignments preserved individual genome-wide ancestry composition, whereas independent circular shifts within each contig additionally preserved contig-specific ancestry composition and the cyclic arrangement of ancestry blocks. We generated each null distribution using 999 permutations. Observed agreement (34.80%; orange dashed line) exceeded the expectations under both random shuffling (32.00%) and circular shifts (32.51%; empirical one-sided permutation $P = 0.001$ for both models).

(C) Contig-specific excess ancestry agreement, calculated as the difference between observed mean pairwise agreement and its analytical expectation conditional on individual contig-specific ancestry composition. Positive excess agreement was observed across all seven major contigs, ranging from 1.91 to 2.81 percentage points. The dashed orange line indicates the genome-wide excess agreement of 2.29 percentage points, weighted by the number of genomic intervals per contig.

(D) Pairwise Spearman correlations between contig-specific matrices of composition-adjusted ancestry agreement. Only the upper triangle of the symmetric correlation matrix is shown. Correlations were predominantly positive (20 of 21 comparisons), although generally weak (mean $\rho = 0.057$).

(E) Leave-one-contig-out (LOCO) assessment of the reproducibility of composition-adjusted ancestry agreement. For each excluded contig, we compared its pairwise agreement matrix with the weighted mean agreement matrix calculated from the remaining six contigs. Blue points indicate observed Spearman correlations, and gray segments indicate the central 95% of the null distributions generated by 999 simultaneous row-and-column permutations of the excluded-contig matrix. All seven correlations were positive and significant after Benjamini-Hochberg correction under the sample-label permutation null model. Adjusted one-sided p-values are shown on the right.

(F) Stability of discrete ancestry-based subclusters within G1 under leave-one-contig-out clustering. We obtained four clusters using complete-linkage hierarchical clustering of Hamming distances calculated from the six retained contigs. Blue bars indicate agreement with the four-cluster classification obtained from all seven contigs within G1, whereas gray bars indicate agreement with the original local ancestry-based classification obtained from the full dataset of 1,585 samples. The moderate concordance with the full G1 classification (mean ARI = 0.535) indicates limited stability of discrete subcluster assignments.

**Captions for Tables S1 to S9** (provided as a separate Excel file)

**Table S1.** Sampling details of *Varroa* mite specimens processed for whole-genome sequencing in this study (n = 1,764) and of reference libraries from NCBI (63 from Techer *et al.* 2022, 315 from other BioProjects, and 109 RADseq libraries).

**Table S2.** Sequencing output of *Varroa* mite libraries and their assignment to the nuclear and mitogenome analyses.

**Table S3.** First report of the mite on *A. mellifera* by country.

**Table S4.** *Varroa* control methods reported by country, with publicly available sources.

**Table S5.** Mitotype and nuclear ancestry of each mite library.

**Table S6.** Host identity inferred from honey bee read counts within each mite library. Counts are given against the two-species reference (*A. mellifera* and *A. cerana*) and against the nine-species Apis mitochondrial reference.

**Table S7.** Weighted $F_{ST}$ (Weir and Cockerham) for the temporal and lineage contrasts cited in the text. Each group holds one adult female per collection, genotyped at the SNPs of the 1,585-library dataset. Intervals are 95% block-jackknife intervals. The permutation *P* value and the 99th percentile of FST in 50-kb windows after permutation are given where permutations were run. NA, not run.

**Table S8**. D statistics (ABBA-BABA). Each test asks whether the group tested (P2) shares more derived alleles with the reference (P3) than the compared group (P1) does, with *V. jacobsoni* as the outgroup. Each group holds one adult female per collection. Standard errors are from a block jackknife over blocks of 5 Mb. The share is ABBA divided by the sum of ABBA and BABA, and 50% is expected without excess sharing.

**Table S9.** J1 ancestry and acaricide resistance genotypes of each single adult female (n = 1,506). J1 alleles are counted at 11,625 diagnostic sites. J1 tracts are runs of markers homozygous for the J1 allele that span 100 kb or more. J1 ancestry and J1 tracts were scored in one mite per collection (n = 1,284). Genotypes are given when every base of the codon was read at least three times. NA, not scored, not genotyped or not recorded.

#### References


1. Dietemann, V. *et al.* Standard methods for varroa research. *J. Apic. Res.* **52**, 1–54 (2013).
2. Anderson, D. L. & Trueman, J. W. *Varroa jacobsoni* (Acari: Varroidae) is more than one species. *Exp. Appl. Acarol.* **24**, 165–189 (2000).
3. Koeniger, G., Koeniger, N., Anderson, D. L., Lekprayoon, C. & Tingek, S. Mites from debris and sealed brood cells of Apis dorsata colonies in Sabah (Borneo) Malaysia, including a new haplotype of Varroa jacobsoni. *Apidologie (Celle)* **33**, 15–24 (2002).
4. Navajas, M. *et al.* New Asian types of*Varroa destructor*:a potential new threat for world apiculture. *Apidologie (Celle)* **41**, 181–193 (2010).

5. Zhou, T. *et al.* Identification of Varroa mites (Acari: Varroidae) infesting *Apis cerana* and *Apis mellifera* in China. *Apidologie (Celle)* **35**, 645–654 (2004).
6. de Guzman, L. I., Rinderer, T. E. & Stelzer, J. A. DNA evidence of the origin of Varroa jacobsoni Oudemans in the Americas. *Biochem. Genet.* **35**, 327–335 (1997).
7. Brettell, L. E. & Martin, S. J. Oldest Varroa tolerant honey bee population provides insight into the origins of the global decline of honey bees. *Sci. Rep.* **7**, 45953 (2017).
8. Esnault, O. Diversité des agents pathogènes de l’abeille dans le Sud-Ouest de l’Océan Indien dans un contexte d’invasion récente de *Varroa destructor* et mortalités associées. (La Réunion, 2018).
9. Hasegawa, N., Techer, M. & Mikheyev, A. S. A toolkit for studying Varroa genomics and transcriptomics: preservation, extraction, and sequencing library preparation. *BMC Genomics* **22**, 54 (2021).
10. Techer, M. A., Roberts, J. M. K., Cartwright, R. A. & Mikheyev, A. S. The first steps toward a global pandemic: Reconstructing the demographic history of parasite host switches in its native range. *Mol. Ecol.* **31**, 1358–1374 (2022).
11. Eliash, N. *et al.* Varroa mites escape the evolutionary trap of haplodiploidy. *bioRxiv* 2024.05. 10.593493 (2024) doi:10.1101/2024.05.10.593493.
12. Huang, Q. & Evans, J. D. Host switch by honey bee parasitic mites leads to symbiont diversification. *J. Invertebr. Pathol.* **203**, 108068 (2024).
13. Zheng, H. *et al.* Genomic signatures underlying the oogenesis of the ectoparasitic mite Varroa destructor on its new host Apis mellifera. *J. Adv. Res.* **44**, 1–11 (2023).
14. Techer, M. A. *et al.* Divergent evolutionary trajectories following speciation in two ectoparasitic honey bee mites. *Commun. Biol.* **2**, 357 (2019).
15. Navajas, M., Le Conte, Y., Solignac, M., Cros-Arteil, S. & Cornuet, J.-M. The complete sequence of the mitochondrial genome of the honeybee ectoparasite mite *Varroa destructor* (Acari: Mesostigmata). *Mol. Biol. Evol.* **19**, 2313–2317 (2002).
16. Wong, T. K. F. *et al.* IQ-TREE 3: phylogenomic inference software using complex evolutionary models. https://ecoevorxiv.org/repository/view/8916/ (2025).
17. Leigh, J. W. & Bryant, D. Popart: Full-feature software for haplotype network construction. *Methods Ecol. Evol.* **6**, 1110–1116 (2015).
18. Crozier, R. H. & Crozier, Y. C. The mitochondrial genome of the honeybee *Apis mellifera*: complete sequence and genome organization. *Genetics* **133**, 97–117 (1993).
19. Schmehl, D. R., Tomé, H. V. V., Mortensen, A. N., Martins, G. F. & Ellis, J. D. Protocol for the in vitro rearing of honey bee (Apis mellifera L.) workers. *J. Apic. Res.* **55**, 113–129 (2016).
20. Meirmans, P. G. Seven common mistakes in population genetics and how to avoid them. *Mol. Ecol.* **24**, 3223–3231 (2015).
21. Lawson, D. J., van Dorp, L. & Falush, D. A tutorial on how not to over-interpret STRUCTURE and ADMIXTURE bar plots. *Nat. Commun.* **9**, 3258 (2018).
22. Moshkov, N., Smetanin, A. & Tatarinova, T. V. Local ancestry prediction with PyLAE. *PeerJ* **9**, e12502 (2021).
23. Green, R. E. *et al.* A draft sequence of the Neandertal genome. *Science* **328**, 710–722 (2010).
